# Extracellular Gate Engineering Enables Chemogenetic Activation of the Adenosine A_2A_ Receptor

**DOI:** 10.64898/2026.11.27.769615

**Authors:** Harufumi Suzuki, Keigo Morikawa, Midori Makino, Hinako Nakane, Tomohiro Doura, Shigeki Kiyonaka

## Abstract

Cell-surface receptors regulate diverse cellular processes, including proliferation and differentiation. The physiological roles of the same receptor can differ across cell types. Thus, molecular strategies that enable selective control of target receptors in specific cells within heterogeneous cell populations are highly desirable. Chemogenetics provides a powerful approach for selective and sustained control of receptor activity in specific cell populations. However, achieving cell-selective control of receptor activity with synthetic ligands while preserving responsiveness to endogenous ligands remains a major challenge. Here, we report a chemogenetic strategy that focuses on controlling ligand access through steric barriers formed by the extracellular loops (ECLs) of G protein-coupled receptors (GPCRs), rather than modifying molecular recognition within the ligand-binding pocket. We conceptualized these steric constraints as an “ECL gate” and combined minimal receptor mutations designed to alleviate its steric constraints with the molecular design of mutant-selective synthetic agonists. Using the adenosine A_2A_ receptor (A_2A_R) as a model GPCR, we conferred selective responsiveness to a synthetic agonist while preserving responsiveness to endogenous adenosine. This approach enabled selective and sustained activation of A_2A_R signaling and induced neurite outgrowth in target cells within mixed cell populations, while minimizing perturbation of A_2A_R signaling in non-target cells. Our findings highlight the ECL gate as a potential new target for engineering the pharmacological responsiveness of GPCRs.

## INTRODUCTION

A wide variety of cell-surface receptors regulate cellular responses, such as proliferation and differentiation, through distinct intracellular signaling pathways.^1–5^ Each receptor type plays distinct physiological roles, and even the same receptor can exert different functions depending on the cell type.^6,7^ Therefore, methodologies that allow selective activation or inhibition of target receptors in specific cell populations are essential for elucidating the roles of receptor functions in complex cellular environments. Photopharmacological approaches, such as caged and photoswitchable ligands, offer precise spatiotemporal control of receptor activity.^8–11^ These approaches are particularly powerful for investigating rapid cellular responses. However, potential ligand diffusion following photoactivation and the need for continuous or repeated photo-irradiation would complicate the prolonged control of cellular responses such as morphological changes and differentiation.^12^

Chemogenetics is a powerful strategy for prolonged and cell-selective control of specific intracellular signaling pathways.^13–23^ Representative examples include DREADD^20,21^ and PSAM/PSEM systems,^22,23^ which employ designer G protein-coupled receptors (GPCRs) and ligand-gated ion channels, respectively. These chemogenetic tools are developed by modifying the ligand-binding sites of native receptors to confer selective responsiveness to synthetic ligands, often through mutagenesis or directed evolution. They have been widely used to investigate and manipulate neuronal circuits and other biological systems.^24,25^ However, these engineered receptors are primarily designed to control intracellular signaling rather than investigate the intrinsic function of native receptors.

To investigate the physiological functions of native receptors, alternative chemogenetic strategies have been developed. In DART^26,27^ and maPORTL systems,^28^ receptor-selective ligands are covalently attached to membrane-anchored HaloTag or SNAP-tag proteins, enabling receptor-selective ligand action in specific cell populations. However, these approaches require the expression of exogenous membrane-anchored tagging proteins in the target cells. Alternatively, introducing minimal mutations into native receptors has emerged as a strategy for modifying their responsiveness to synthetic ligands. For example, coordination chemogenetics enables allosteric regulation of receptor activity by metal ions or metal complexes through the introduction of metal-coordinating sites.^29–34^ Mutations in extracellular loops (ECLs) have also been employed to alter the molecular recognition of selective antagonists.^35–37^ Despite these advances, the rational design of mutant receptors that selectively respond to synthetic agonists while retaining their responsiveness to endogenous ligands remains challenging.

Here, we report a chemogenetic strategy for GPCRs, focusing on the ligand access gate formed by the ECLs. By combining minimal mutations in the ECL gate with synthetic agonist design, we sought to achieve selective activation of engineered receptors while preserving their responsiveness to endogenous ligands. Taking advantage of the extensive structural information available for the adenosine A_2A_ receptor (A_2A_R), we developed a mutant A_2A_R–synthetic agonist pair that enables prolonged, cell-selective control of receptor activation and morphological changes.

## RESULTS AND DISCUSSION

### Design Strategy for ECL Gate Engineering

In many GPCRs, ECLs are positioned near the entrance to the ligand-binding pocket within the transmembrane region. Their conformations and inter-residue interactions impose structural constraints on ligand access.^38–40^ We termed this structural barrier the “ECL gate” and proposed a chemogenetic strategy based on engineering its structural constraints (**Figure 1**). Our design involves synthetic agonists whose access to the binding pocket is restricted by the ECL gate in wild-type (WT) receptors. By introducing mutations into ECL gate to alleviate this restriction, we envisioned that synthetic agonists would selectively activate the mutant receptors. Unlike conventional approaches that directly modify ligand recognition within the binding pocket, we expected our strategy to enable selective activation by synthetic agonists while preserving responsiveness to endogenous ligands.

**Figure 1.**
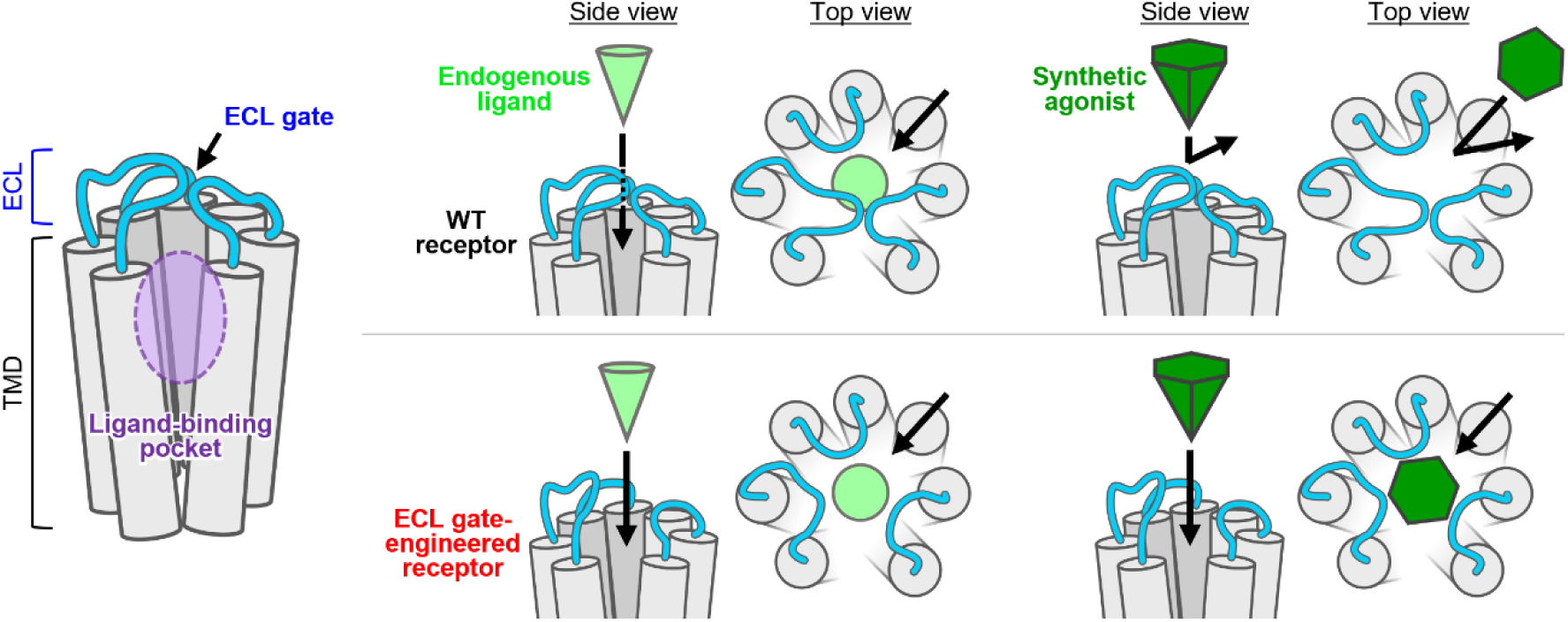
Design of an ECL gate-engineering strategy for selective activation of target receptors with synthetic agonists. Schematic illustration of ECL gate-mediated restriction restriction of synthetic agonist access to the binding pocket of the WT receptor (upper) and the proposed strategy for selective activation of ECL gate-engineered receptors using a synthetic agonist (lower). TMD, transmembrane domain. The ECLs are shown in cyan.

### Identification and Engineering of the ECL gate in A_2A_R

A_2A_R is one of four adenosine receptor subtypes (A_1_R, A_2A_R, A_2B_R, and A_3_R), all belonging to the GPCR family, and is involved in diverse physiological processes, including immune responses and neuronal functions (**Figure 2a**).^41–44^ The extensive structural information available for A_2A_R in complex with various ligands provides a valuable basis for identifying and engineering the ECL gate.^45,46^

**Figure 2.**
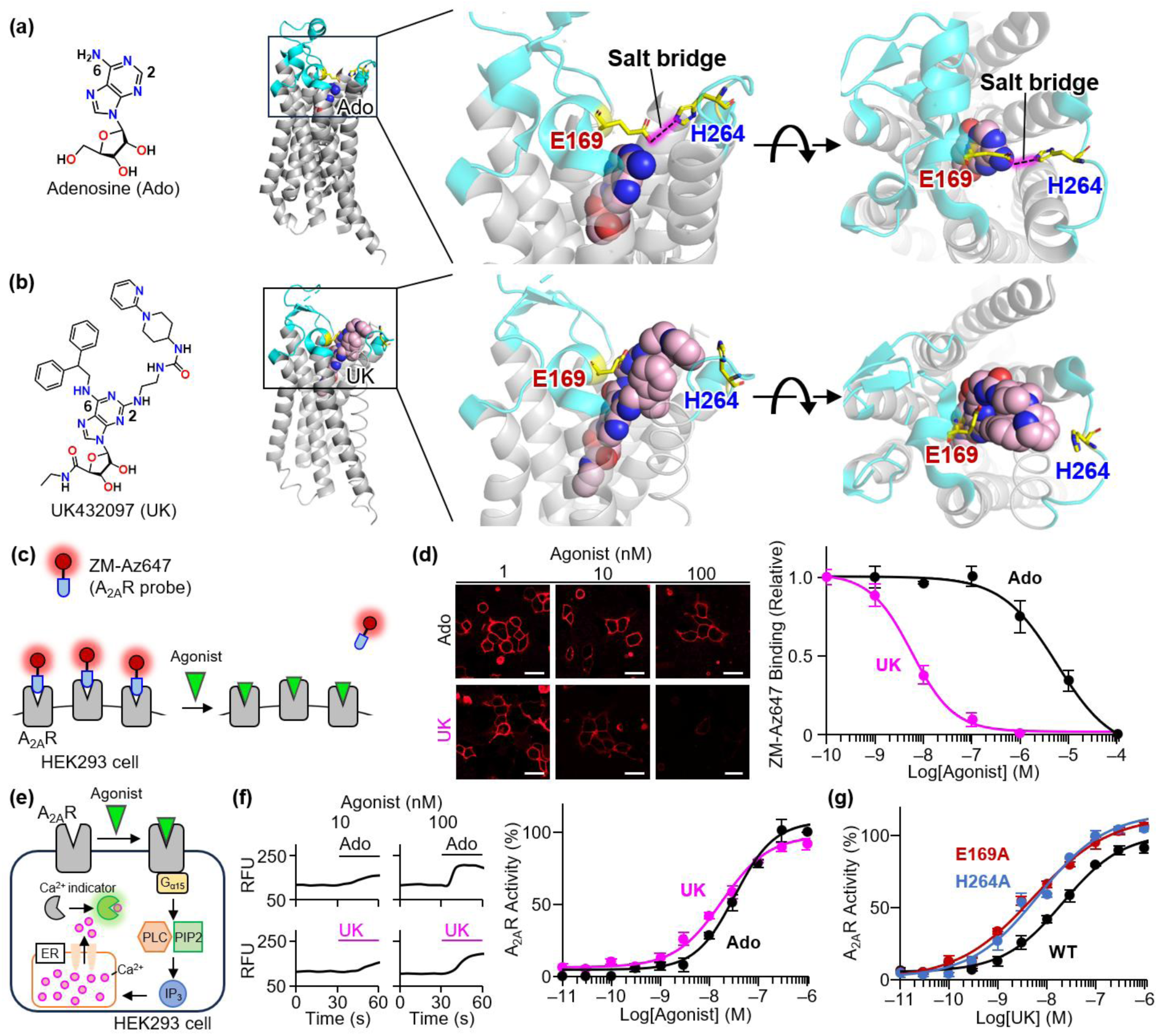
Identification and functional characterization of the ECL gate in A_2A_R. (a) Left, chemical structure of adenosine (Ado). Right, crystal structure of A_2A_R bound to Ado (Protein Data Bank (PDB): 2YDO). The ECLs are shown in cyan. (b) Left, chemical structure of UK432097 (UK). Right, crystal structure of A_2A_R bound to UK (PDB: 3QAK). The ECLs are shown in cyan. (c) Schematic illustration of competitive displacement of ZM-Az647, a fluorescent A_2A_R probe, by agonists to evaluate their binding affinities for A_2A_R. (d) Competition between ZM-Az647 and Ado or UK for binding to cell-surface A_2A_R. Left, representative fluorescence images of HEK293 cells expressing WT A_2A_R. Scale bar, 50 µm. Right, concentration-dependent changes in cell-surface fluorescence intensity in response to Ado (black) or UK (magenta) in the presence of 100 nM ZM-Az647. Cell-surface fluorescence intensity of ZM-Az647 was quantified by confocal microscopy. Fluorescence intensities measured in the presence of 100 nM ZM-Az647 and either 1 nM Ado or 0.1 nM UK were normalized to 1. The *K*_i_ values of Ado and UK for WT A_2A_R were 200 ± 76 nM and 0.20 ± 0.035 nM, respectively. Data are presented as mean ± standard error of the mean (SEM) from three independent experiments (n > 15 cells per condition). (e) Schematic illustration of a Ca^2+^ mobilization assay using Cal-520, a fluorescent Ca^2+^ indicator, to evaluate agonist-induced A_2A_R activation in HEK293 cells. (f) Agonist-induced Ca^2+^ responses in HEK293 cells co-expressing WT A_2A_R and Gα_15_. Left, representative traces for WT A_2A_R stimulated by Ado (black bar) or UK (magenta bar). Right, concentration–response curves for Ado (black) and UK (magenta) at WT A_2A_R. A_2A_R activity is expressed as a percentage of the response induced by 1 µM Ado, which was set to 100%. Data are shown as the mean ± SEM. (g) Concentration–response curves for UK at WT A_2A_R (black), A_2A_R(E169A) (red), and A_2A_R(H264A) (blue). A_2A_R activity is expressed as a percentage of the response induced by 1 µM Ado, which was set to 100%. Data are shown as the mean ± SEM.

To explore the structural elements of the ECL gate that regulate A_2A_R responses, we focused on UK432097, a high-affinity synthetic agonist of A_2A_R (**Figure 2b**). Previous structural analyses revealed that UK432097 interacts with the ECLs in addition to the ligand-binding pocket.^47^ This interaction is associated with conformational changes in the ECLs that are not observed in the adenosine-bound structure (**Figures 2a,b**).^47,48^ We first evaluated the binding affinity of UK432097 for cell-surface A_2A_R. For this purpose, we employed a competitive binding assay using ZM-Az647, a fluorescent probe targeting A_2A_R (**Figures S1a–c**).^35^ Treatment of HEK293 cells expressing A_2A_R with ZM-Az647 resulted in a concentration-dependent increase in fluorescence intensity at the plasma membrane (**Figures S1d,e**). This fluorescence was reduced by the addition of a competitive ligand, ZM241385, confirming specific and reversible binding of ZM-Az647 to A_2A_R (**Figures S1f,g**). Using this competitive binding assay, we determined the apparent binding affinity (*K*_i_) of UK432097 for cell-surface A_2A_R to be 0.20 ± 0.035 nM (**Figures 2c,d** and **Figure S2**). The same assay yielded a *K*_i_ value of 200 ± 76 nM for adenosine, indicating that UK432097 exhibits approximately 1,000-fold higher binding affinity than adenosine.

We next evaluated the activation of A_2A_R-mediated intracellular signaling by UK432097. HEK293 cells coexpressing A_2A_R and Gα_15_ were subjected to Ca^2+^ mobilization assay using the fluorescent Ca^2+^ indicator Cal-520 (**Figure 2e**).^11^ As shown in **Figure S3a**, both UK432097 and adenosine elicited A_2A_R-mediated intracellular Ca^2+^ responses. We then examined the concentration-dependent Ca^2+^ responses to both agonists and determined their half-maximal effective concentrations (EC_50_ values) to be 21 ± 2.5 nM for UK432097 and 27 ± 4.0 nM for adenosine (**Figure 2f**, **Figure S3b** and **Table 1**). Thus, despite the approximately 1,000-fold difference in binding affinity, the two agonists exhibited comparable EC_50_ values.

**Table 1.** EC_50_ values of adenosine and adenosine derivatives for WT A_2A_R and A_2A_R mutants.

|  | WT A<sub>2A</sub>R | A<sub>2A</sub>R(E169A) |  | A<sub>2A</sub>R(H264A) |  | A<sub>2A</sub>R(E169K) |  |
|  | EC<sub>50</sub> value<br>(a) | EC<sub>50</sub> value<br>(b) | Ratio<br>(a/b) | EC<sub>50</sub> value<br>(c) | Ratio<br>(a/c) | EC<sub>50</sub> value<br>(d) | Ratio<br>(a/d) |
|---|---|---|---|---|---|---|---|
| adenosine | 27 ± 4.0 | 36 ± 8.4 | 0.75 | 33 ± 1.8 | 0.82 | 41 ± 10 | 0.66 |
| UK432097 | 21 ± 2.5 | 5.2 ± 0.68 | 4.0 | 6.8 ± 1.9 | 3.1 | - | - |
| **1** | 580 ± 140 | 1,700 ± 840 | 0.34 | 1,900 ± 410 | 0.31 | - | - |
| **2** | 360 ± 45 | 8.4 ± 4.3 | 43 | 20 ± 4.4 | 18 | - | - |
| **3** | 76 ± 33 | 5.1 ± 8.8 | 15 | 14 ± 2.6 | 5.4 | - | - |
| **4** | 92 ± 13 | 4.5 ± 12 | 20 | 26 ± 4.7 | 3.5 | - | - |
| **7** | 21,000 ± 11,000 | - | - | - | - | 74 ± 34 | 284 |

To investigate the structural basis of this discrepancy, we compared the previously reported structures of A_2A_R bound to either adenosine or UK432097.^47,48^ In the adenosine-bound structure, a salt bridge is formed between E169 and H264 in the ECLs (**Figure 2a**). In contrast, this interaction is disrupted in the UK432097-bound structure (**Figure 2b**). These structural differences led us to hypothesize that the E169–H264 interaction acts as an ECL gate that restricts the access of UK432097 to the ligand-binding pocket. However, interactions with the ECLs may stabilize receptor–ligand complex once formed. To test this hypothesis, we prepared A_2A_R(E169A) and A_2A_R(H264A) mutants to disrupt the salt bridge (**Figure S4a**). Both mutants exhibited approximately 3–4-fold lower EC_50_ values for UK432097 than wild-type (WT) A_2A_R (**Figure 2g** and **Table 1**), whereas their EC_50_ values for adenosine remained largely unaffected (**Figure S4b** and **Table 1**). These results suggest that modifying inter-residue interactions within the ECLs can enhance responsiveness to a synthetic agonist while largely preserving responses to the endogenous agonist.

### Screening and Optimization of Engineered A_2A_R–Synthetic Agonist Pairs

To achieve greater mutant selectivity beyond the modest enhancement observed with UK432097 in A_2A_R(E169A) and A_2A_R(H264A) mutants, we explored combinations of synthetic agonists and ECL gate-engineered A_2A_R mutants.

We first investigated the effects of structural modifications of synthetic agonists on the activation of WT and the A_2A_R mutants. Given that UK432097 contains substituents at both 2- and 6-positions of the purine ring (**Figure 2b**), we compared derivatives substituted at each position (**Figure 3a** and **Figure S5a**). Ca^2+^ mobilization assay in HEK293 cells expressing WT A_2A_R or its mutants revealed that compound **1**, bearing a benzyl group at the 2-position of the purine ring, exhibited a relatively high EC_50_ value for WT A_2A_R (580 ± 140 nM), which was modestly increased by the E169A and H264A mutations (**Figure S5** and **Table 1**). In contrast, the 6-position-substituted derivative **3** exhibited an EC_50_ value of 76 ± 33 nM for WT A_2A_R, which decreased by 15- and 5.4-fold in A_2A_R(E169A) and A_2A_R(H264A), respectively (**Figures 3a,b** and **Table 1**). We further examined compounds **2** and **4**, which are the 6-position-substituted adenosine derivatives with different spacer lengths between the adenosine moiety and the phenyl group (**Figures 3a**). Among them, compound **2**, with the phenyl group directly attached to the amino group at the 6-position, exhibited EC_50_ values that were 43- and 18-fold lower for A_2A_R(E169A) and A_2A_R(H264A), respectively, than for WT A_2A_R (**Figures 3b** and **Table 1**). These results suggest that 6-substituted adenosine derivatives are potential candidates for selective activation of ECL gate-engineered A_2A_R mutants.

**Figure 3.**
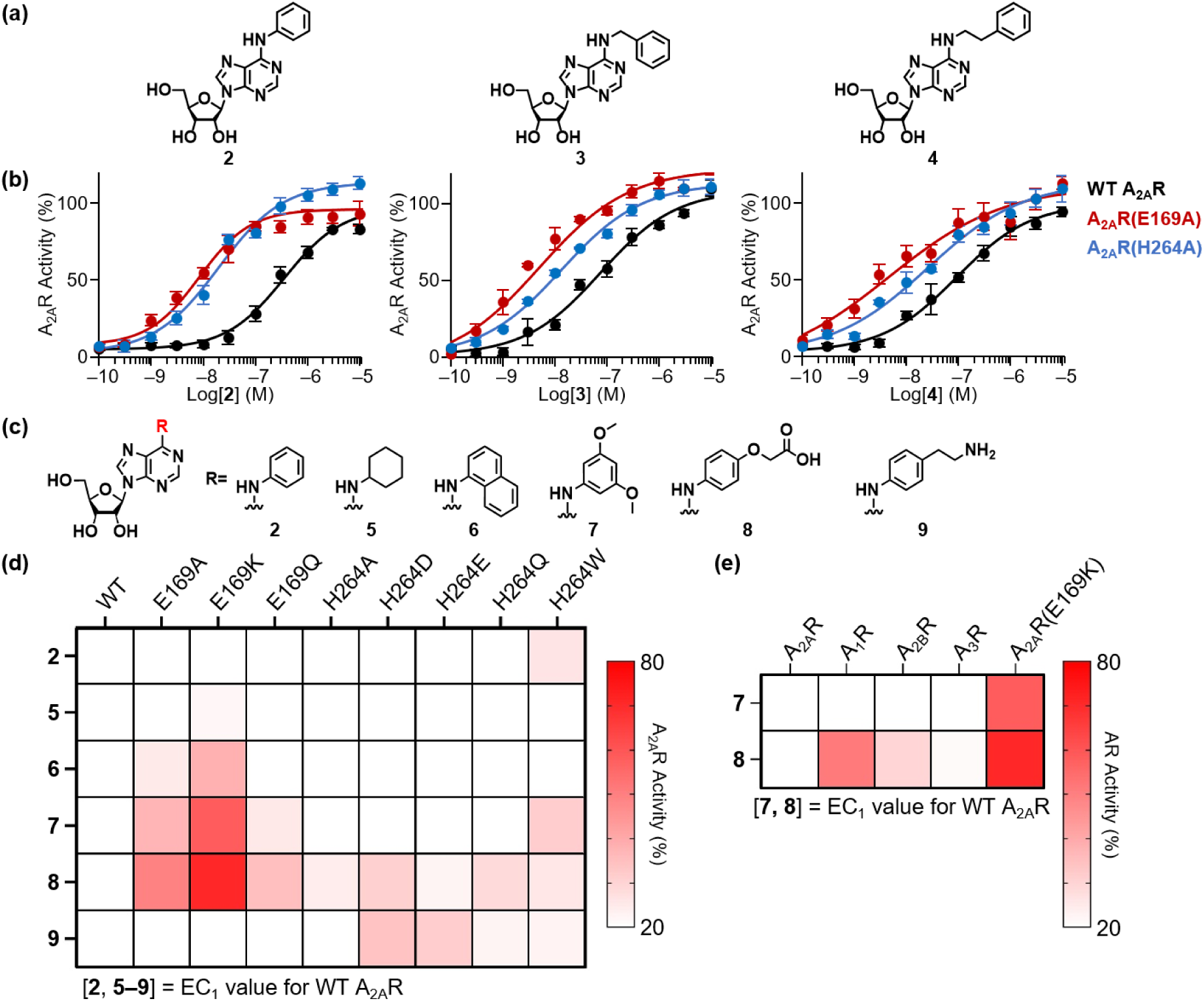
Screening of ECL gate-engineered A_2A_R mutant–synthetic agonist pairs. (a) Chemical structures of compounds **2**, **3**, and **4**. (b) Concentration–response curves for **2** (left), **3** (center), and **4** (right) at WT A_2A_R (black), A_2A_R(E169A) (red), and A_2A_R(H264A) (blue). Data are shown as the mean ± SEM. (c) Chemical structures of 6-substituted derivatives (**5**–**9**) of compound **2**. (d) Heat map showing A_2A_R activity in response to 6-substituted adenosine derivatives at concentrations corresponding to their respective EC_1_ values for WT A_2A_R. A_2A_R activity induced by 1 µM Ado was set to 100%. (e) Heat map showing AR activity in response to **7** and **8** at concentrations corresponding to their respective EC_1_ values for WT A_2A_R. AR activity induced by 1 µM Ado was set to 100%.

Based on these findings, we synthesized compounds **5**–**9** by replacing the phenyl group of compound **2** with various substituents (**Figure 3c**). We also generated A_2A_R mutants with amino acid substitutions at either E169 or H264. Given that preserving responsiveness to the endogenous agonist is essential for our chemogenetic strategy, we selected mutants exhibiting intact Ca^2+^ responses to 100 nM adenosine comparable to those of WT A_2A_R (**Figure S6**).

To identify agonist–receptor pairs that preferentially activate mutant A_2A_R while minimizing WT A_2A_R activation, we set the screening concentration of each compound to its EC_1_, defined as the concentration eliciting 1% of the maximal WT A_2A_R response (**Figure S7** and **Table S1**). As shown in the heat map (**Figure 3d**), Ca^2+^ responses varied substantially depending on the combination of compound and receptor mutant. This screening identified compounds **7** and **8** as promising candidates that elicited pronounced responses in several mutants, particularly A_2A_R(E169K).

We next evaluated the selectivity of compounds **7** and **8** across adenosine receptor subtypes. Ca^2+^ mobilization assay in HEK293 cells expressing A_1_R, A_2B_R, or A_3_R revealed that compound **8** activated A_1_R and A_2B_R in addition to A_2A_R(E169K), indicating insufficient subtype selectivity (**Figure 3e** and **Figure S8**). In contrast, compound **7** showed minimal activation of other adenosine receptor subtypes under the tested conditions (**Figure 3e**). Based on these results, we selected the A_2A_R(E169K)–compound **7** pair for further investigation.

### Characterization of the A_2A_R(E169K)–Compound 7 Pair

We next characterized the selected A_2A_R(E169K)–compound **7** pair in detail. We first examined the effects of the E169K mutation on the receptor function. The EC_50_ value of adenosine for A_2A_R(E169K) was 41 ± 10 nM, comparable to that for WT A_2A_R (27 ± 4.0 nM) (**Figure 4a**, **Figure S9**, and **Table 1**). To assess cell-surface expression, N-terminally HA-tagged WT A_2A_R and A_2A_R(E169K) were expressed in HEK293 cells and immunostained with an anti-HA antibody under non-permeabilized conditions. As shown in **Figure 4b**, the cell-surface fluorescence intensity of A_2A_R(E169K) was comparable to that of WT A_2A_R. These results indicate that the E169K mutation has minimal effects on endogenous agonist responsiveness and cell-surface expression of A_2A_R.

**Figure 4.**
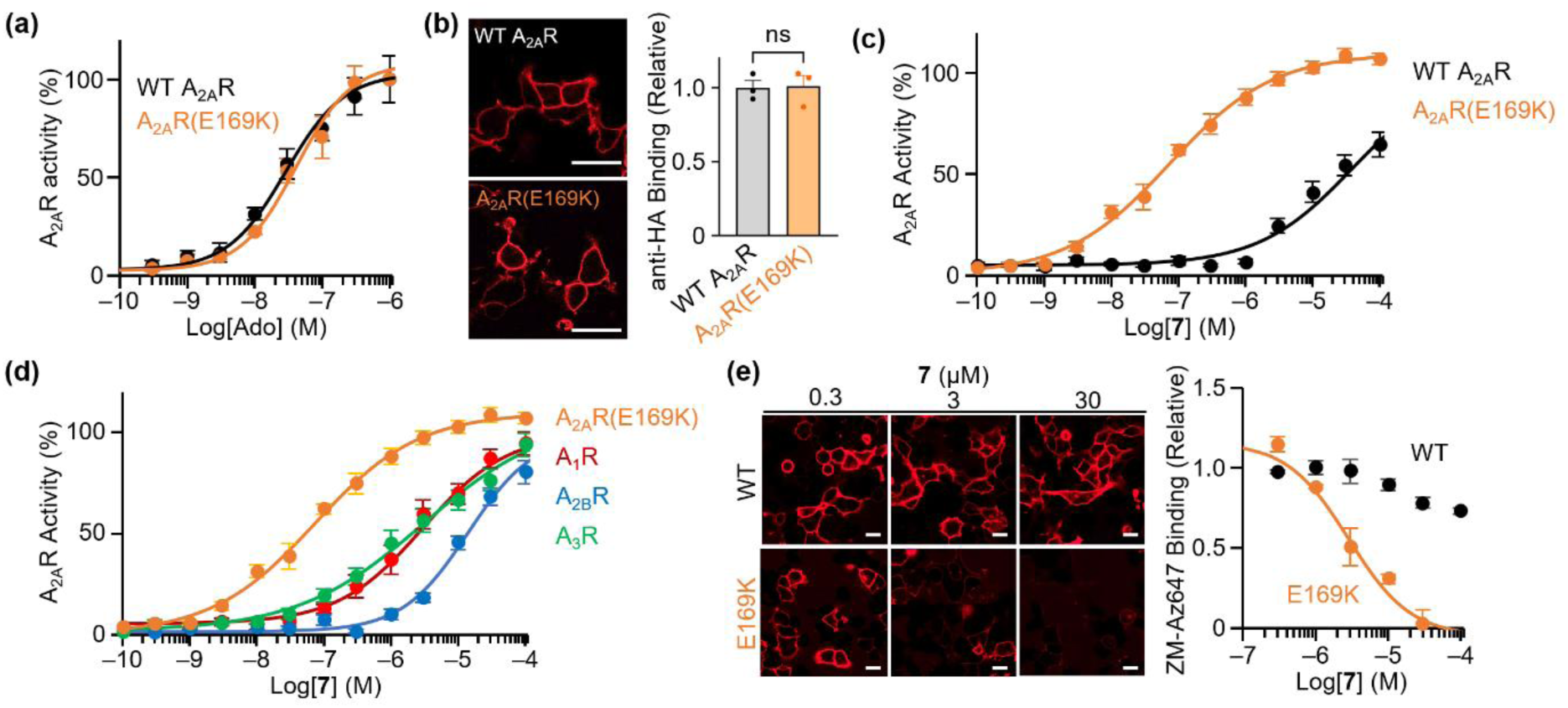
Characterization of the A_2A_R(E169K)–compound 7 pair. (a) Concentration–response curves for Ado at WT A_2A_R (black) and A_2A_R(E169K) (orange). Data are shown as the mean ± SEM. (b) Cell-surface expression of WT A_2A_R and A_2A_R(E169K) in HEK293 cells. Left, representative fluorescence images of HEK293 cells expressing N-terminally HA-tagged WT A_2A_R or A_2A_R(E169K), stained with an Alexa Fluor 647-conjugated anti-HA antibody. Scale bar, 20 µm. Right, quantification of cell-surface fluorescence intensity of A_2A_R(E169K). The mean cell-surface fluorescence intensity of WT A_2A_R was normalized to 1. Data are shown as the mean ± SEM of three independent experiments (>15 cells per condition). One-way ANOVA with Dunnett’s multiple comparisons test, with WT A_2A_R as the control. ns, not significant. (c) Concentration-response curves for **7** at WT A_2A_R (black) and A_2A_R(E169K) (orange). Data are shown as the mean ± SEM. (d) Concentration-response curves for **7** at ARs. Data are shown as the mean ± SEM. (e) Competitive displacement of ZM-Az647 by **7** from cell-surface A_2A_R. ZM-Az647 was used at 100 nM for WT A_2A_R and 300 nM for A_2A_R(E169K). Left, representative fluorescence images of HEK293 cells expressing WT A_2A_R or A_2A_R(E169K). Scale bar, 20 µm. Right, concentration–response curves for **7**. Cell-surface fluorescence intensity of ZM-Az647 was quantified by confocal microscopy. Fluorescence intensities in cells expressing WT A_2A_R or A_2A_R(E169K), treated with 100 nM or 300 nM ZM-Az647, respectively, were normalized to 1. The *K*_i_ value of **7** for WT A_2A_R could not be determined, whereas that for A_2A_R(E169K) was 520 ± 270 nM. Data are shown as the mean ± SEM (>15 cells per condition).

We then quantitatively evaluated the potency and receptor selectivity of compound **7**. In HEK293 cells, compound **7** activated A_2A_R(E169K) with an EC_50_ of 74 ± 34 nM, representing an approximately 300-fold increase in potency compared with WT A_2A_R (EC_50_ = 21,000 ± 11,000 nM) (**Figure 4c**, **Figure S10**, and **Table 1**). Importantly, the EC_50_ values for A_1_R, A_2B_R, and A_3_R were 3,000 ± 1,500 nM, 14,000 ± 3,100 nM, and 3,000 ± 1,600 nM, respectively, demonstrating more than 40-fold selectivity for A_2A_R(E169K) over the other adenosine receptor subtypes (**Figure 4d** and **Figure S11**).

We next examined whether this functional selectivity was associated with differences in ligand binding affinity. Competitive binding assays using ZM-Az647 yielded a *K*_i_ value of 520 ± 270 nM for A_2A_R(E169K), whereas only limited displacement of the probe was observed for WT A_2A_R even at 100 μM compound **7** (**Figure 4e**, **Figures S12** and **S13**). These results indicate that the enhanced potency of compound **7** toward A_2A_R(E169K) is accompanied by preferential binding to the mutant receptor. Together, these findings support ECL gate engineering as a potential strategy for introducing synthetic agonist selectivity while preserving responsiveness to the endogenous agonist. The A_2A_R(E169K)–compound **7** pair thus provides a promising platform for chemogenetic control of adenosine A_2A_R signaling.

### Cell-Selective Chemogenetic Control of A_2A_R through ECL Gate-Engineering

To demonstrate the utility of the A_2A_R(E169K)–compound **7** pair for chemogenetic control, we investigated its ability to selectively regulate A_2A_R signaling in PC12 cells. PC12 cells are widely used as a model of neuronal differentiation, exhibiting neurite outgrowth in response to nerve growth factor (NGF) and hypoxic conditions.^49,50^ We recently demonstrated that A_2A_R signaling regulates neurite outgrowth in PC12 cells under hypoxic conditions using an antagonist-resistant A_2A_R mutant (ESCAPE-A_2A_R) (**Figure 5a**).^35^ Although the ESCAPE strategy relies on an antagonist-resistant A_2A_R mutant to preserve receptor signaling in target cells during antagonist treatment, the same treatment can also inhibit WT A_2A_R signaling in non-target cells. We therefore investigated whether the present ECL gate-engineered chemogenetic strategy could enable cell-selective activation of A_2A_R signaling while minimizing perturbation of WT A_2A_R signaling in non-target cells.

**Figure 5.**
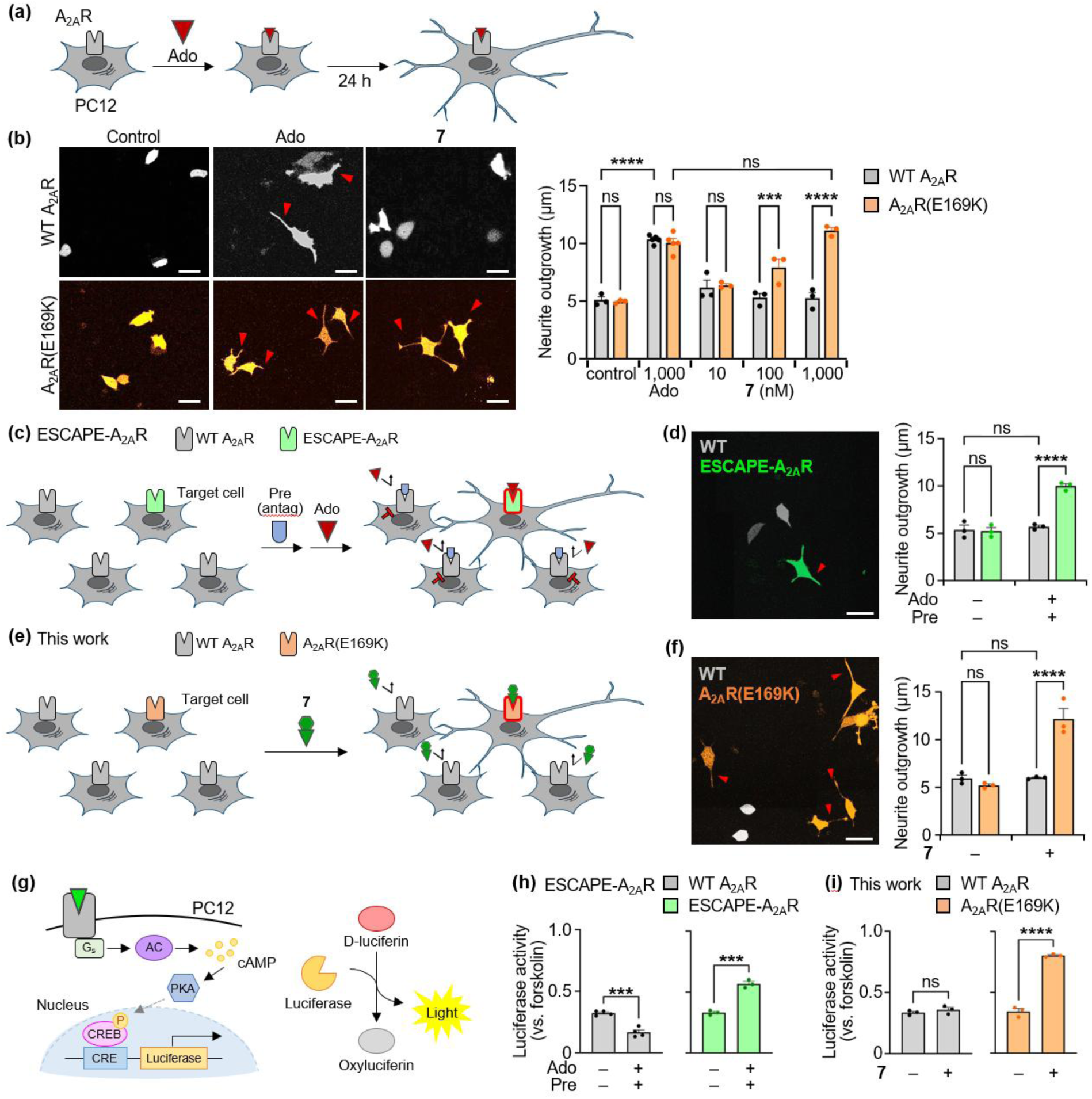
Selective and sustained control of A_2A_R(E169K) expressed in PC12 cells. (a) Schematic illustration of neurite outgrowth induced by A_2A_R signaling. (b) Evaluation of the contribution of A_2A_R signaling to neurite outgrowth. Left, representative fluorescence images of PC12 cells co-expressing AcGFP with either WT A_2A_R or A_2A_R(E169K). Cells were cultured under indicated conditions for 24 h before imaging. Scale bar, 30 µm. Right, quantification of neurite outgrowth (longest neurite per cell). Data are shown as the mean ± SEM of three independent experiments (>15 cells per condition). Two-way ANOVA with Tukey’s multiple comparisons test. ****P < 0.0001; ***P < 0.001; ns, not significant. (c),(e) Schematic illustrations of the (c) ESCAPE and (e) ECL gate-engineering strategies for selective and sustained activation of A_2A_R signaling in target PC12 cells. Pre: preladenant, antagonist: antag. (d),(f) Evaluation of A_2A_R signaling in neurite outgrowth using co-cultured PC12 cells expressing WT A_2A_R and (d) ESCAPE-A_2A_R or (f) A_2A_R(E169K). Left, representative fluorescence images of co-cultured PC12 cells co-expressing AcGFP and WT A_2A_R or co-expressing DsRed and ESCAPE-A_2A_R or A_2A_R(E169K). Cells were cultured under indicated conditions for 24 h before imaging. Scale bar, 30 µm. Right, quantification of neurite outgrowth (longest neurite per cell). [Ado] = 1 µM, [Pre] = 100 nM, [**7**] = 1 µM. Data are shown as the mean ± SEM of three independent experiments (>15 cells per condition). Two-way ANOVA with Tukey’s multiple comparisons test. ****P < 0.0001; ns, not significant. (g) Schematic illustration of a luciferase reporter assay for measuring A_2A_R-mediated cAMP production in PC12 cells. (h),(i) Agonist-induced cAMP responses in PC12 cells expressing WT A_2A_R (gray), ESCAPE-A_2A_R (green) and A_2A_R(E169K) (orange). Relative luciferase activity was normalized to the ΔRLU obtained in the presence of 20 µM forskolin. Unpaired *t*-test. ****P < 0.0001; ***P < 0.001; ns, not significant. Data are shown as the mean ± SEM.

We first examined whether the A_2A_R(E169K)–compound **7** pair retained its selectivity in PC12 cells. WT A_2A_R or A_2A_R(E169K) was coexpressed with Gα_15_, and receptor activation was assessed by Ca^2+^ imaging using the ratiometric fluorescent indicator Fura-2. Treatment with 1,000 nM adenosine elicited robust Ca^2+^ responses in cells expressing either receptor. In contrast, 1,000 nM compound **7** induced Ca^2+^ responses in cells expressing A_2A_R(E169K), but not in those expressing WT A_2A_R (**Figure S14**). These results indicate that compound **7** selectively activated A_2A_R(E169K) in PC12 cells.

We next investigated whether this selective receptor activation could induce a sustained cellular response. PC12 cells expressing WT A_2A_R or A_2A_R(E169K) were treated with adenosine or compound **7**, and neurite outgrowth was evaluated by confocal microscopy 24 h after treatment. As shown in **Figure 5b**, 1,000 nM adenosine induced neurite outgrowth in cells expressing either receptor, whereas no appreciable outgrowth was observed in the absence of agonist treatment. In contrast, compound **7** induced neurite outgrowth in cells expressing A_2A_R(E169K) in a concentration-dependent manner, without a significant effect on cells expressing WT A_2A_R. These results indicate that selective activation of the engineered receptor by compound **7** can induce long-term cellular responses.

To evaluate cell selectivity, we examined neurite outgrowth in mixed populations of PC12 cells. Here, we compared the previously developed ESCAPE strategy with the A_2A_R(E169K)–compound **7** system developed in this study (**Figures 5c,e**). As shown in **Figures 5d** and **5f**, both strategies selectively induced neurite outgrowth in cells expressing their respective engineered receptors within mixed populations containing cells expressing WT A_2A_R. We then compared the effects of the two strategies on A_2A_R signaling in target and non-target cells using a cAMP-responsive reporter assay (**Figure 5g**). In the ESCAPE system, co-treatment with adenosine and preladenant, an A_2A_R-selective antagonist, for 10 h significantly increased reporter activity in PC12 cells expressing ESCAPE-A_2A_R (**Figure 5h**). However, this treatment also significantly reduced reporter activity in non-target cells expressing WT A_2A_R, likely due to antagonist-mediated inhibition of WT A_2A_R signaling. In the ECL gate-engineered system, treatment with compound **7** for 10 h increased reporter activity in cells expressing A_2A_R(E169K), without significantly affecting reporter activity in cells expressing WT A_2A_R (**Figure 5i**). Together, these results demonstrate that the A_2A_R(E169K)–compound **7** pair enables selective control of A_2A_R signaling and long-term cellular responses in mixed cell populations while minimizing pharmacological perturbation of non-target cells. This proof of concept highlights the potential of ECL gate-engineering as a chemogenetic strategy for cell-selective activation of GPCR signaling.

## CONCLUSIONS

In this study, we developed a chemogenetic strategy based on the concept of an “ECL gate,” a steric barrier formed by ECLs of GPCRs that restricts ligand access to the binding pocket. This strategy combines receptor mutations designed to alleviate the steric constraints of the ECL gate with the development of synthetic agonists. Using A_2A_R as a model receptor, we identified A_2A_R(E169K), which retains responsiveness to the endogenous agonist adenosine while exhibiting selective activation by compound **7**. The A_2A_R(E169K)–compound **7** pair enabled cell-selective activation of A_2A_R signaling and induction of neurite outgrowth in mixed populations of PC12 cells. Furthermore, this selective activation was achieved while minimizing perturbation of A_2A_R signaling in non-target cells.

Conventional receptor engineering strategies have primarily focused on modifying molecular recognition within the ligand-binding pocket. In contrast, our approach targets the ECL gate that regulates ligand access to the pocket. This strategy introduces ligand accessibility as a new design concept for conferring selective responsiveness to synthetic agonists while preserving responsiveness to endogenous agonists. Although the general applicability of ECL gate engineering remains to be demonstrated, the involvement of ECLs in regulating ligand access in multiple GPCRs suggests its potential for broader application. More broadly, ECL gate engineering may offer a versatile strategy for tuning GPCR responsiveness to diverse ligands, opening new avenues for the design of receptors with tailored pharmacological properties.

## SUPPORTING INFORMATION

Supporting information includes experimental section, additional figures and tables, and SI references.

## ACKNOWLEDGEMENTS

The authors acknowledge the Chemical Instrumentation Facility, Nagoya University, for technical assistance and the use of a compact (Bruker) equipped with electron spray ionization (ESI). This work was funded by Grants-in-Aid for JST SPRING, Grant Number JPMJSP2125 to H.S., Scientific Research (KAKENHI) (Grant Number 25K02453, 26K08528, and 25H01331 to T.D., 24H02265, 24H00492, and 24K21823 to S.K.), Naito Science and Technology Promotion Foundation (T.D.), the Takeda Science Foundation (S.K.) and supported AMED Grant Number 24zf0127012 to S.K.

## AUTHOR CONTRIBUTIONS

All authors have given approval to the manuscript.

## NOTES

The authors declare no competing financial interests.

