## Supporting information for "Extracellular Gate Engineering Enables Chemogenetic Activation of the Adenosine A_2A_ Receptor"

*doura_t@chembio.nagoya-u.ac.jp

*kiyonaka@chembio.nagoya-u.ac.jp


#### Table of Contents



| | |
|---|---|
| **Supplementary Notes** | **Pages S2–S7** |
| **Supplementary Scheme (Scheme S1)** | **Page S8** |
| **Supplementary Table (Table S1)** | **Page S9** |
| **Supplementary Figures (Figures S1–S14)** | **Pages S10–S23** |
| **Supplementary References** | **Page S24** |

### Supplementary Notes

#### Materials and instruments for organic synthesis

All chemical reagents and solvents were purchased from commercial suppliers (Tokyo Chemical Industry (TCI), Fujifilm-Wako Pure Chemical Corporation, Kanto Chemical Co., Inc., Sigma-Aldrich, or Lumiprobe) and used without further purification. Thin layer chromatography (TLC) was performed on silica gel 60 F254 precoated glass plates (Merck Millipore) and visualized by fluorescence quenching and ninhydrin staining. Chromatographic purification was performed using Wakosil C-200 (spherical, 64-210 µm, Fujifilm-Wako) and silica gel 60 N (spherical, neutral, 40-50 µm, Kanto Chemical). $^1H$ NMR (300 MHz) spectra were measured in deuterated solvents on a Bruker AVANCE III HD 300 spectrometer. Chemical shifts were reported as the delta scale in ppm calibrated to tetramethylsilane ($\delta = 0$ ppm) or $CD_2HOD$ ($\delta = 3.30$ ppm, in MeOH-$d_4$) or $CD_2HSOCD_3$ ($\delta = 2.50$ ppm, in DMSO-$d_6$) for $^1H$ NMR. Multiplicities are abbreviated as follows: s = singlet, d = doublet, brd = broad doublet, t = triplet, q = quartet, dd = doublet of doublets, m = multiplet. High-resolution mass spectra were measured on a compact (Bruker) equipped with electrospray ionization (ESI). Reversed-phase HPLC (RP-HPLC) was performed on a Hitachi Chromaster system equipped with a 5410 UV detector, a 5110 pump, and a YMC-Pack ODS-A column (S-5 µm, 250 × 20 mm). UV/vis detection was at 250 nm.

#### Synthesis of adenosine derivatives

The synthetic routes are shown in Scheme S1. Compounds **1–6** were synthesized as previously reported with modifications.[S1–6]

##### Compound **7**

A reaction mixture of 6-chloroadenosine (**10**, 30 mg, 0.105 mmol) and 3,5-dimethoxyaniline (48 mg, 0.31 mmol, 3.0 eq.) in *N,N*-dimethylformamide (DMF, 2 mL) was stirred at 80 °C under a nitrogen atmosphere for 2 days. The solution was adsorbed on silica gel and concentrated *in vacuo*. The mixture was purified by column chromatography (silica gel, chloroform/methanol = 100/0 to 19/1) to afford crude mixture. The crude mixture was purified by RP-HPLC (10 mM ammonium acetate aqueous solution / $CH_3CN$ = 50 : 50 to 30 : 70 (linear gradient over 40 min), flow rate; 3 mL/min, detection; UV (250 nm)) to give **7** (5.3 mg, 0.013 mmol, 12% yield) as a white solid. $^1H$ NMR (300 MHz, $CDCl_3$) $\delta$ 8.37 (s, 1H), 7.90 (s, 1H), 7.03 (d, $J$ = 2.1 Hz, 2H), 6.26 (t, $J$ = 2.1 Hz, 2H), 5.84 (d, J = 7.2 Hz, 1H), 5.07 (dd, $J$ = 7.2, 5.1 Hz, 1H), 4.51 (d, $J$ = 5.1 Hz, 1H), 4.37 (s, 1H), 3.98 (brd, $J$ = 12.6 Hz, 2H), 3.82 (s, 6H). HR-ESI MS m/z calcd for $C_{18}H_{22}O_6N_5^+$ [M+$H^+$] 404.1565, found 404.1567.

##### Compound **11**

A reaction mixture of 6-chloroadenosine (**10**, 57 mg, 0.20 mmol) and 4-aminophenol (65 mg, 0.60 mmol, 3.0 eq.) in DMF (2 mL) was stirred at 60 °C under a nitrogen atmosphere overnight. The solution was adsorbed on silica gel and concentrated *in vacuo*. The mixture was purified by column chromatography (silica gel, chloroform/methanol = 20/1 to 10/1) to afford **11** (54 mg, 0.15 mmol, 75% yield) as a beige solid. $^1H$ NMR (300 MHz, MeOH-$d_4$) $\delta$ 8.33 (s, 1H), 8.27 (s, 1H), 7.51 (dd, $J$ = 9.0, 4.5 Hz, 2H), 6.81 (dd, $J$ = 9.0, 4.5 Hz, 2H), 5.98 (d, $J$ = 6.3 Hz, 1H), 4.76 (dd, $J$ = 6.3, 5.1 Hz, 2H), 4.33 (dd, $J$ = 5.1, 2.7 Hz, 1H), 4.18 (q, $J$ = 2.7 Hz, 1H), 3.90 (dd, $J$ = 12.6, 2.7 Hz, 1H), 3.77 (dd, $J$ = 12.6, 2.7 Hz, 1H).

#### Compound **12**

A reaction mixture of compound **11** (54 mg, 0.15 mmol), ethyl bromoacetate (20 μL, 0.18 mmol, 1.2 eq.) and $K_2CO_3$ (31 mg, 0.225 mmol, 1.5 eq.) in DMF (1.5 mL) was stirred at 80 °C under a nitrogen atmosphere overnight. The resulting mixture was filtered by suction to remove the solid, and the filtrate was adsorbed on silica gel and concentrated *in vacuo*. The mixture was purified by column chromatography (silica gel, chloroform/methanol = 20/1 to 15/1) to afford **12** (18 mg, 0.042 mmol, 28% yield) as a pale orange solid. $^1H$ NMR (300 MHz, MeOH-$d_4$) $\delta$ 8.35 (s, 1H), 8.31 (s, 1H), 7.68 (dd, $J$ = 9.0, 4.5 Hz, 2H), 6.96 (dd, $J$ = 9.0, 4.5 Hz, 2H), 5.99 (d, $J$ = 6.3 Hz, 1H), 4.76 (dd, $J$ = 6.3, 5.1 Hz, 2H), 4.71 (s, 2H), 4.33 (dd, $J$ = 5.1, 2.7 Hz, 1H), 4.26 (q, $J$ = 7.2 Hz, 2H), 4.19 (q, $J$ = 2.7 Hz, 1H), 3.90 (dd, $J$ = 12.6, 2.7 Hz, 1H), 3.75 (dd, $J$ = 12.6, 2.7 Hz, 1H), 1.30 (t, $J$ = 7.2 Hz, 3H).

#### Compound **8**

To a solution of compound **12** (18 mg, 0.042 mmol) in tetrahydrofuran (THF, 1 mL) were added 2.5 M aqueous NaOH (170 μL, 0.42 mmol, 10 eq.) and water (1.5 mL) at room temperature under a nitrogen atmosphere. The reaction mixture was stirred for 2 h and then quenched with aqueous $NH_4Cl$. The solvent was removed under reduced pressure, and the residue was extracted with acetonitrile/acetic acid (5:1). The crude product was purified by RP-HPLC (10 mM ammonium acetate aqueous solution / $CH_3CN$ = 5:95 to 30:70, linear gradient over 25 min; flow rate, 3 mL/min; detection, UV at 250 nm) to afford compound **8** (2.9 mg, 6.9 μmol, 17% yield) as a white solid. $^1H$ NMR (300 MHz, DMSO-$d_6$) $\delta$ 9.74 (s. 1H), 8.47 (s, 1H), 8.31 (s, 1H), 7.66 (dd, $J$ = 9.0, 4.5 Hz, 2H), 6.80 (dd, $J$ = 9.0, 4.5 Hz, 2H), 5.93 (d, $J$ = 6.0 Hz, 1H), 5.53 (d, $J$ = 6.0 Hz, 1H), 5.41 (dd, $J$ = 6.0, 4.2 Hz, 1H), 5.25 (d, $J$ = 4.2 Hz, 1H), 4.63 (d, $J$ = 6.0 Hz, 1H), 4.16–4.19 (m, 3H), 4.00–3.97 (m, 1H). HR-ESI MS m/z calcd for $C_{18}H_{18}O_7N_5^-$ $[M-H^-]$ 416.1212, found 416.1199.

#### Compound **13**

A mixture of 6-chloroadenosine (**10**, 50 mg, 0.17 mmol), tert-butyl 4-aminophenethylcarbamate (124 mg, 0.52 mmol, 3.0 eq.), and triethylamine (TEA, 80 μL) in DMF (3 mL) was stirred at 65 °C under a nitrogen atmosphere for 4 days. The reaction mixture was concentrated *in vacuo*. The crude product was purified by column chromatography (silica gel, chloroform/methanol = 49:1 to 11:1) to afford a crude product, which was washed with $CHCl_3$ to give compound **13** (48 mg, 0.095 mmol, 56% yield) as a white solid. $^1H$ NMR (300 MHz, MeOH-$d_4$) $\delta$ 8.37 (s, 1H), 8.35 (s, 1H), 7.72 (brd, $J$ = 8.4 Hz, 2H), 7.30 (brd, $J$ = 8.4 Hz, 2H), 6.00 (d, $J$ = 6.3 Hz, 1H), 4.77 (dd, $J$ = 6.3, 5.1 Hz, 1H), 4.34 (dd, $J$ = 5.1, 2.7 Hz, 1H), 4.18 (q, $J$ = 2.7 Hz, 1H), 3.90 (dd, $J$ = 12.6, 2.7 Hz, 1H), 3.76 (dd, $J$ = 12.6, 2.7 Hz, 1H), 2.76 (t, $J$ = 6.9 Hz, 2H), 1.43 (s, 9H), 1.27 (t, $J$ = 6.9 Hz, 2H).

##### Compound 9

A solution of compound **13** (30 mg, 62 μmol) in $CH_2Cl_2$ (1 mL) was treated with trifluoroacetic acid (TFA, 50 μL) at room temperature under a nitrogen atmosphere. After stirring for 7.5 h, additional $CH_2Cl_2$ (1 mL) was added, and the reaction mixture was stirred for another 16.5 h. Subsequently, TFA (50 μL) was added, and the mixture was stirred for a further 7.5 h. Then, additional TFA (100 μL) and $CH_2Cl_2$ (1 mL) were added, and the reaction mixture was stirred for another 16 h. The reaction mixture was concentrated under reduced pressure, and the residue was purified by RP-HPLC using 0.1% TFA in acetonitrile and 0.1% TFA in water (5:95 to 20:80, v/v) to afford compound **9** (3.2 mg, 8.3 μmol, 13% yield) as a white solid. $^1H$ NMR (300 MHz, MeOH-$d_4$) $\delta$ 8.43 (s, 1H), 8.37 (s, 1H), 7.78 (brd, J = 8.4 Hz, 2H), 7.30 (brd, J = 8.4 Hz, 2H), 6.03 (d, J = 6.0 Hz, 1H), 4.75 (dd, J = 6.0, 5.1 Hz, 1H), 4.34 (dd, J = 5.1, 2.7 Hz, 1H), 4.18 (q, J = 2.7 Hz, 1H), 3.92 (dd, J = 12.6, 2.7 Hz, 1H), 3.77 (dd, J = 12.6, 2.7 Hz, 1H), 3.22 (t, J = 7.8 Hz, 2H), 2.97 (t, J = 7.8 Hz, 2H). HR-ESI MS m/z calcd for $C_{18}H_{23}O_4N_6^+$ $[M+H^+]$ 387.1775, found 387.1772.

#### Construction of expression vectors

The expression vectors pSI($A_{2A}R$) for $A_{2A}R$, pSI($A_1R$) for $A_1R$, pSI($A_{2B}R$) for $A_{2B}R$, pSI($A_3R$) for $A_3R$, pIRES2-AcGFP1($A_{2A}R$) for $A_{2A}R$, pIRES2-AcGFP1(2HA-$A_{2A}R$) for $A_{2A}R$ and pCAGGS($G\alpha_{15}$) for $G\alpha_{15}$ were previously described.[S7,S8] Site-directed mutagenesis of $A_{2A}R$ was performed using the Q5® Site-Directed Mutagenesis kit (NEB) according to the manufacturer’s instructions.

The NEBuilder HiFi DNA Assembly reaction mixtures were transformed into ECOS™ Competent E. coli DH5α (NIPPON GENE, cat. no. 310-06236). Transformed E. coli was grown overnight at 37 °C on agar plates with 40 μg $mL^{-1}$ kanamycin or 200 μg $mL^{-1}$ ampicillin selection. Individual colonies were picked for liquid culture in LB medium supplemented with 20 μg $mL^{-1}$ kanamycin or 100 μg $mL^{-1}$ ampicillin, and plasmid DNA was subsequently isolated using a NucleoSpin® Plasmid Transfection-grade kit (Takara Bio) with endotoxin removal. All cDNA regions of the plasmids were verified by Sanger sequencing (Eurofins genomics).

#### HEK293 cell culture and transfection

HEK293 cells (ATCC) were cultured in a humidified atmosphere at 5% $CO_2$ at 37 °C using Dulbecco’s modified Eagle’s medium (DMEM, Gibco or Nacalai) supplemented with 10% fetal bovine serum (FBS) (Sigma-Aldrich or Nichirei) and 100 units $mL^{-1}$ penicillin and 100 µg $mL^{-1}$ streptomycin. For transfection, the culture medium was replaced with DMEM-GlutaMAX (Gibco) supplemented with 10% dialyzed FBS (Gibco or Serana Europe), 100 units $mL^{-1}$ penicillin, and 100 µg $mL^{-1}$ streptomycin to reduce cytotoxicity. Cells were transfected with expression plasmids using Lipofectamine 3000 (Invitrogen) according to the manufacturer’s instructions. For co-transfections, plasmids were mixed at a 1:1 ratio by mass. 4 h after transfection, the medium was replaced with fresh medium, and the $Ca^{2+}$ mobilization assays were performed 24 h post-transfection.

#### PC12 cell culture and transfection

PC12 cells were cultured in a humidified atmosphere at 5% $CO_2$ at 37 °C using DMEM (Nacalai) supplemented with 10% horse serum (HS) (Gibco), 5% fetal bovine serum (FBS) (Nichirei) and 100 units $mL^{-1}$ penicillin and 100 µg $mL^{-1}$ streptomycin. For transfection, the culture medium was replaced with DMEM supplemented with 10% HS, 5% FBS, 100 units $mL^{-1}$ penicillin, and 100 µg $mL^{-1}$ streptomycin. Cells were transfected with pSI($A_{2A}R$) using Lipofectamine 3000 according to the manufacturer’s instructions. 4 h after transfection, the medium was replaced with fresh medium.

#### $Ca^{2+}$ mobilization assay

Transfected HEK293 cells were seeded onto 96-well advanced culture plates (Greiner Bio-One) at $2.0 \times 10^4$ cells per well and incubated for 14–16 h at 37 °C under 5% $CO_2$. Cells were then incubated with Cal-520 AM (final concentration 5 µM; AAT Bioquest) in DMEM-GlutaMAX supplemented with 10% dialyzed FBS, 100 units $mL^{-1}$ penicillin, and 100 µg $mL^{-1}$ streptomycin for 4 h at 37 °C under 5% $CO_2$.

Test compounds were diluted to the indicated concentrations in pre-warmed HEPES-buffered saline (HBS; 20 mM HEPES pH 7.4, 107 mM NaCl, 6 mM KCl, 1.2 mM $MgSO_4$, 2 mM $CaCl_2$, 11.5 mM glucose) and kept at 37 °C. Cells were washed three times with HBS using an AquaMax 2000 microplate washer (Molecular Devices). Cells were stimulated with test compounds, and the fluorescence intensity was measured at 525 nm (excitation at 490 nm) using a FlexStation 3 microplate reader (Molecular Devices). The changes in fluorescence were fitted with GraphPad Prism 10 (GraphPad Software) using the following equation: $a + (b-a)/(1 + (c/x)^\wedge d)$. The half-maximal effective concentration ($EC_{50}$) values were calculated.

#### Confocal live cell imaging of cell-surface $A_{2A}$Rs in HEK293 cells

HEK293 cells were transfected with pIRES2-AcGFP1(2HA-$A_{2A}$R) or pIRES2-AcGFP1($A_{2A}$R) vectors using Lipofectamine 3000 according to the manufacturer’s instructions. 24 h after transfection, cells were seeded onto poly-L-lysine-coated glass-bottom dishes and incubated for an additional 24 h at 37 °C under 5% $CO_2$.

To investigate the expression levels of $A_{2A}$R mutants on the plasma membrane by immunostaining, cells were washed with HBS and incubated with Alexa Fluor® 647-conjugated anti-HA tag antibody (Cell Signaling Technology, #37297; 1:200 dilution in HBS) for 60 min at room temperature to prevent endocytosis and then washed twice with HBS prior to imaging.

For binding assays on the cell surface $A_{2A}$R, cells were washed twice with HBS and incubated with ZM-Az647 (an $A_{2A}$R-selective fluorescent probe) diluted in HBS to the indicated concentrations. For competitive inhibition assays, cells expressing $A_{2A}$R were incubated with 100 nM or 300 nM ZM-Az647 and indicated concentrations of test compounds for 30 min at room temperature to allow binding to reach equilibrium prior to imaging.

Confocal live imaging was performed with LSM900 confocal microscope (Carl Zeiss) equipped with a 63× oil-immersion objective (numerical aperture (NA) 1.4). Fluorescence images were acquired by excitation at 488 or 640 nm derived from diode lasers. Cell surface fluorescent intensity was quantified by line scan analysis of transfection marker-positive cells by ZEN blue (Carl Zeiss) and calculated with subtraction of background. The changes in fluorescence intensity were fitted with GraphPad Prism 10 using a one-site binding model (ax/(b + x)) to determine the dissociation constant ($K_d$) of ZM-Az647 and a four-parameter logistic equation (a + (b-a)/(1 + (x/c)^d)) to determine the half-maximal inhibitory concentrations ($IC_{50}$) of adenosine, UK432097, and **7**. The inhibition constant ($K_i$) values for adenosine, UK432097 or **7** were calculated from the $IC_{50}$ values using the Cheng-Prusoff equation: $K_i = IC_{50}/(1 + ([L]/K_d))$, where $[L]$ is the concentration of ZM-Az647 (100 or 300 nM).

#### Evaluation of neurite outgrowth in PC12 cells

To evaluate neurite outgrowth in $A_{2A}$R-expressing PC12 cells, transfected PC12 cells ($A_{2A}$R) were seeded onto poly-L-lysine-coated glass-bottom dishes at $2.0 \times 10^4$ cells per dish and incubated for 24 h at 37 °C under 5% $CO_2$. Cells were treated with test compounds diluted in DMEM supplemented with 1% dialyzed HS, 100 units $mL^{-1}$ penicillin, and 100 µg $mL^{-1}$ streptomycin.

Imaging was performed with an LSM900 confocal microscope. Fluorescence images were acquired by excitation at 488 nm and 561 nm derived from diode lasers. Neurite outgrowth was quantified by measuring the longest neurite per cell using ImageJ.

#### cAMP-dependent luciferase reporter gene assay

The cAMP-dependent luciferase reporter gene assay was performed using a FlexStation 3 microplate reader. PC12 cells were transfected with pSI($A_{2A}R$) and pGL4.29(Luc2-CRE-Hygro) (Promega) vectors using Lipofectamine 3000 according to the manufacturer’s instructions. Transfected cells were seeded onto 96-well plates at $3.0 \times 10^4$ cells per well and incubated for 14–16 h at 37 °C under 5% $CO_2$. Test compounds were diluted to the indicated concentrations in pre-warmed DMEM supplemented with 10% HS, 5% FBS, 100 units $mL^{-1}$ penicillin, and 100 µg $mL^{-1}$ streptomycin. Cells were stimulated with test compounds, and incubated for 10 h at 37 °C under 5% $CO_2$. 50 µL of medium were aspirated using an AquaMax 2000 microplate washer. Bright-Glo solution (Promega) was added, 50 µL per well. After incubation for 3–5 min at room temperature, luminescence was counted using a FlexStation 3 microplate reader. Relative luminescence units (RLU) were exported into Excel spreadsheets, and GraphPad Prism was used for analysis of data.

#### Statistical analysis

All data are presented as mean ± SEM. We accumulated the data for each condition from at least three independent experiments. We evaluated statistical significance with unpaired *t*-test, one-way ANOVA with Dunnett’s multiple comparisons test, or two-way ANOVA with Tukey’s multiple comparisons test. A value of $P < 0.05$ was considered significant.

### Supplementary Scheme

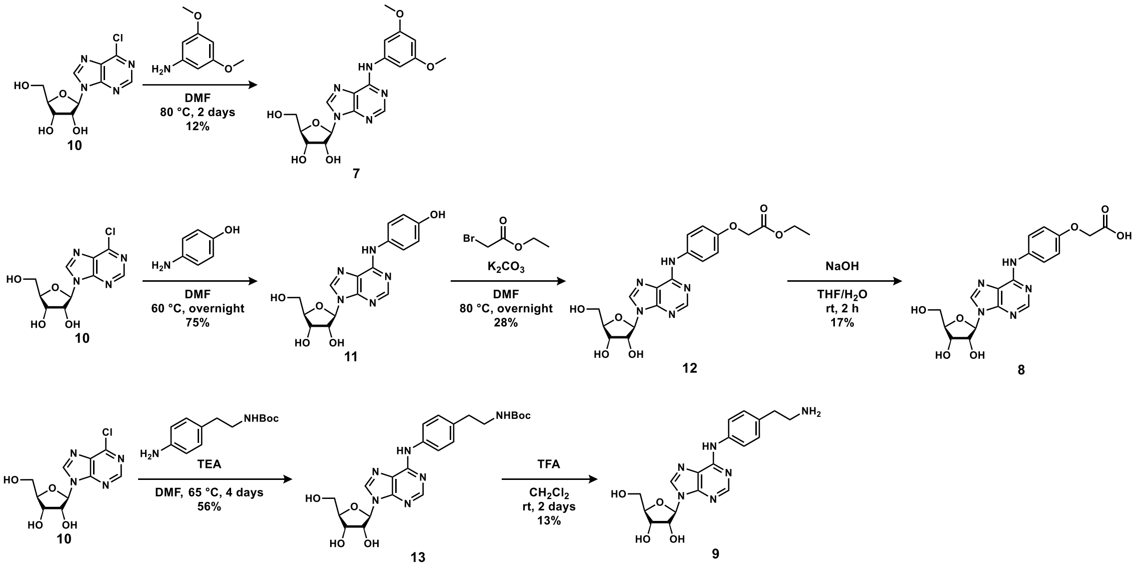



**Scheme S1.** Synthesis of 6-position-substituted adenosine derivatives **7**, **8**, and **9**.

### Supplementary Table

**Table S1. $EC_{50}$ and $EC_1$ values of compound 2 and its derivatives for WT $A_{2A}R$.**

| | $EC_{50}$ for WT $A_{2A}R$ (nM) | $EC_1$ for WT $A_{2A}R$ (nM) |
|---|---|---|
| **2** | 360 ± 45 | 1.6 |
| **5** | 130 ± 56 | 0.69 |
| **6** | 570 ± 59 | 4.0 |
| **7** | 21,000 ± 11,000 | 97 |
| **8** | 4,000 ± 940 | 88 |
| **9** | 130 ± 60 | 0.80 |

### Supplementary Figures

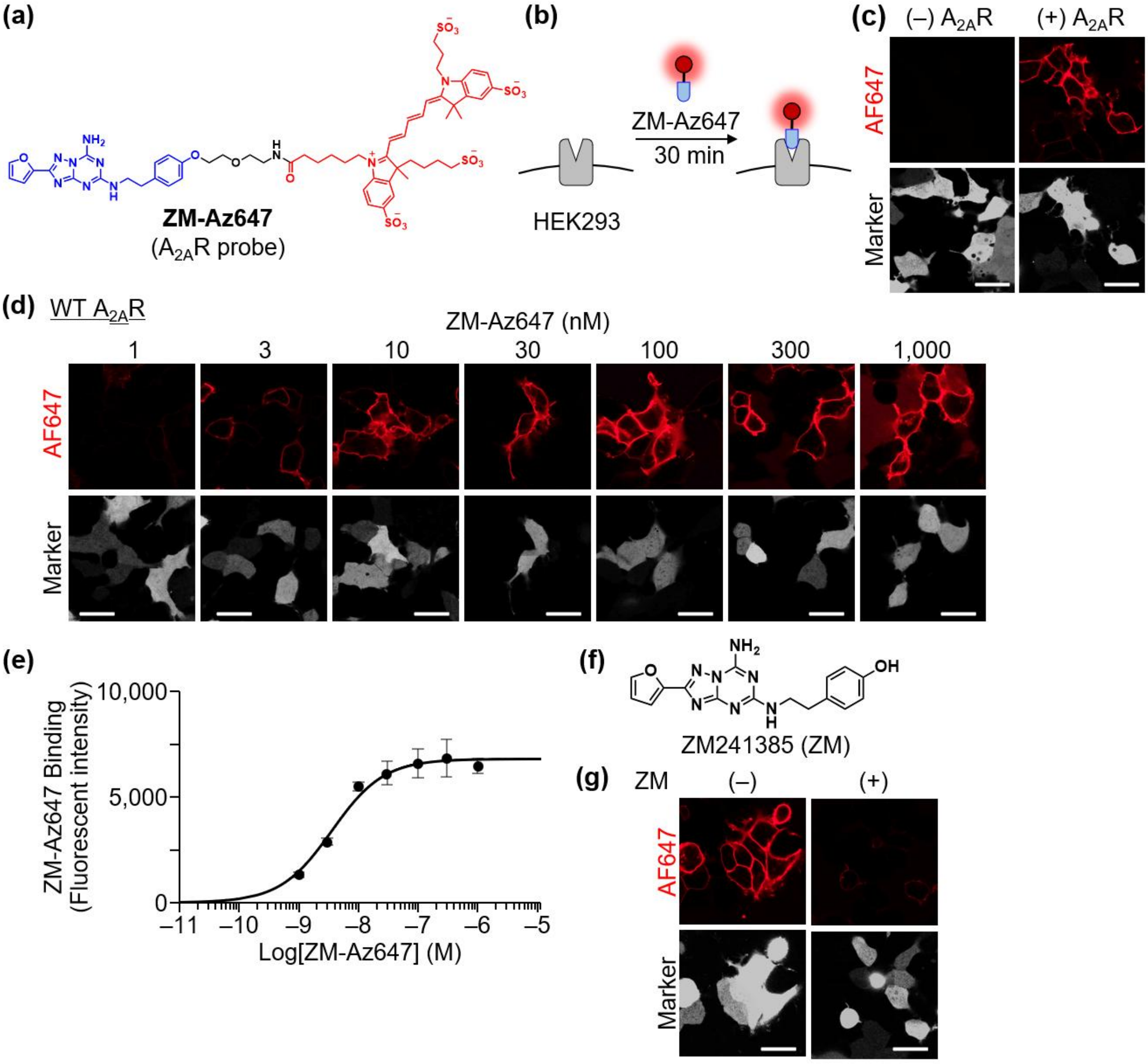



**Figure S1. Characterization of ZM-Az647 binding to $A_{2A}R$ in HEK293 cells.**
(a) Chemical structure of ZM-Az647, a fluorescent probe targeting $A_{2A}R$. (b) Schematic illustration of ZM-Az647 binding to $A_{2A}R$. (c) Representative images of HEK293 cells without (left) or with (right) $A_{2A}R$ expression in the presence of 100 nM ZM-Az647. Scale bar, 50 µm. (d) Representative images of HEK293 cells expressing WT $A_{2A}R$ incubated with increasing concentrations of ZM-Az647 (upper). AcGFP fluorescence is shown in the lower panels as a transfection marker. Scale bar, 50 µm. (e) Concentration-dependent binding of ZM-Az647 to WT $A_{2A}R$. Cell-surface fluorescence intensity of ZM-Az647 was quantified using confocal microscopy. $K_d$ value of ZM-Az647 for WT $A_{2A}R$ was 3.5 ± 0.55 nM. Data are shown as the mean ± standard error of the mean (SEM) from three independent experiments (>15 cells per condition). (f) Chemical structure of the $A_{2A}R$ antagonist ZM241385 (ZM). (g) Competitive binding assay of ZM-Az647 and ZM241385 to cell-surface WT $A_{2A}R$. Representative images of HEK293 cells expressing WT $A_{2A}R$ incubated with 100 nM ZM-Az647 in the absence (left) or presence (right) of 100 nM ZM (upper). AcGFP fluorescence is shown in the lower panels as a transfection marker. Scale bar, 50 µm.

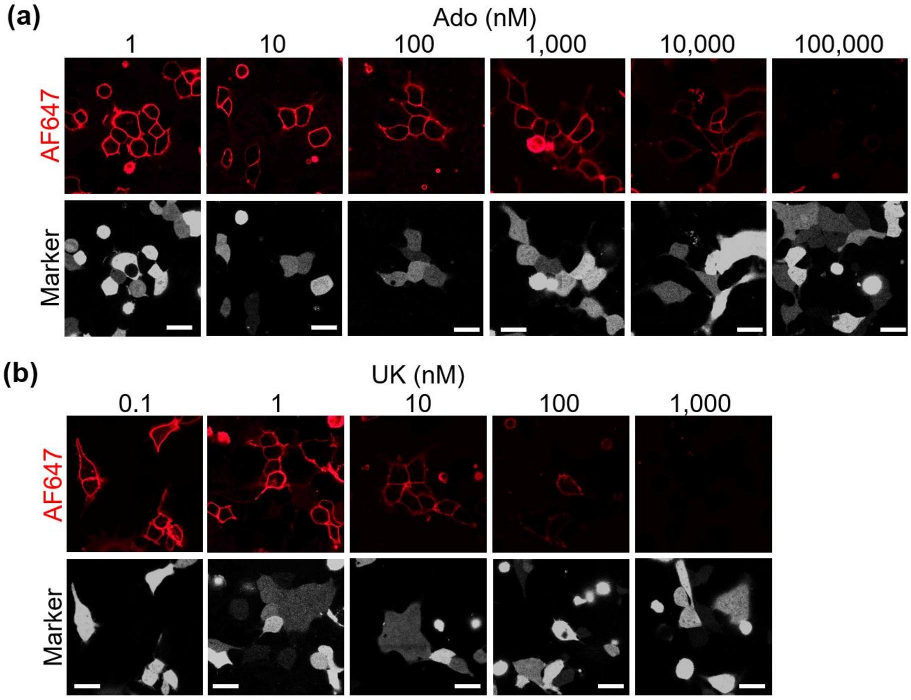


**Figure S2. Competitive binding of ZM-Az647 with Ado or UK at WT $A_{2A}R$.**
Competitive inhibition of ZM-Az647 binding to cell-surface WT $A_{2A}R$ by (a) Ado or (b) UK. Representative images of HEK293 cells expressing WT $A_{2A}R$ incubated with 100 nM ZM-Az647 in the presence of increasing concentrations of Ado or UK. AcGFP fluorescence is shown in the lower panels as a transfection marker. Scale bar, 50 μm.

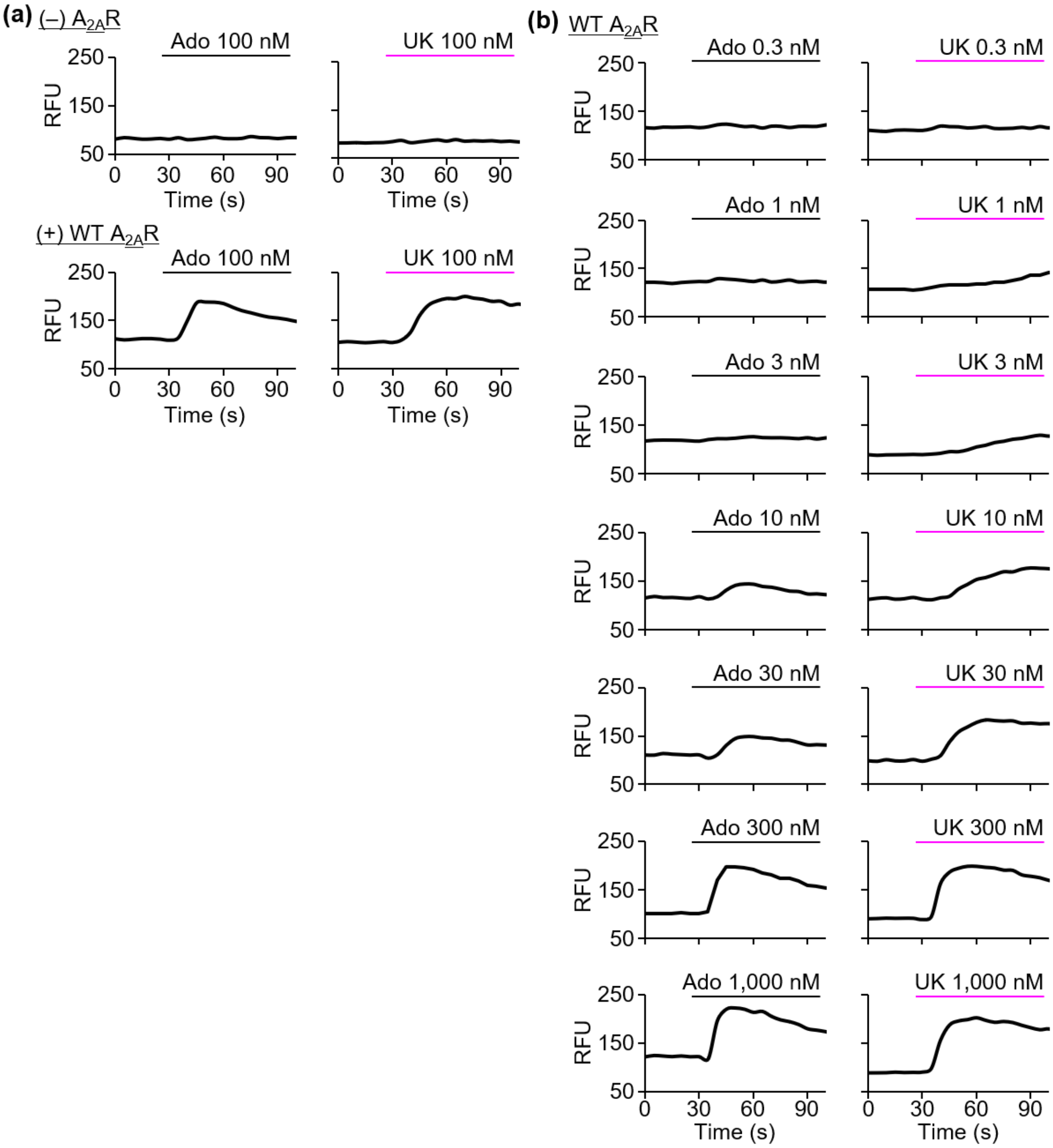


**Figure S3. Evaluation of agonist-induced $Ca^{2+}$ responses in HEK293 cells with or without $A_{2A}R$ expression.**

(a) $Ca^{2+}$ responses in HEK293 cells without (upper) or with (lower) $A_{2A}R$ expression were monitored using Cal-520, a fluorescent $Ca^{2+}$ indicator. Representative traces of $Ca^{2+}$ responses following stimulation with 100 nM Ado (black bar) or UK (magenta bar). Fluorescence signals are expressed in relative fluorescence units (RFU). (b) $Ca^{2+}$ responses in $A_{2A}R$-expressing HEK293 cells were monitored using Cal-520. Cells were stimulated by increasing concentrations of Ado (black bar) or UK (magenta bar). Fluorescence signals are expressed in RFU.

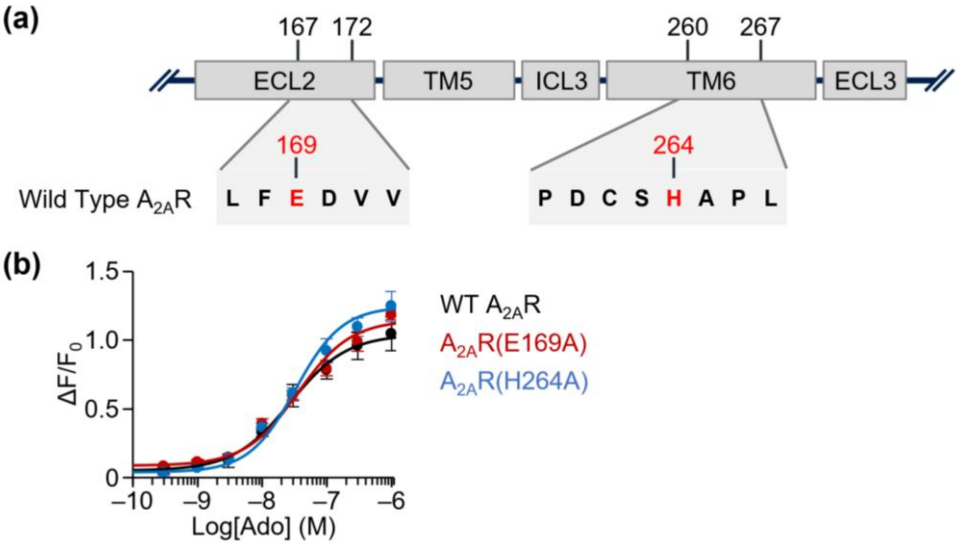


**Figure S4. Design of $A_{2A}R$(E169A) and $A_{2A}R$(H264A) mutants and evaluation of their responsiveness to Ado.**

(a) Amino acid residues selected for ECL gate-engineering of WT $A_{2A}R$ are highlighted in red. (b) Agonist-induced $Ca^{2+}$ responses in HEK293 cells co-expressing $A_{2A}R$ and $G\alpha_{15}$. Concentration-response curves for Ado in cells expressing WT $A_{2A}R$ (black), $A_{2A}R$(E169A) (red) or $A_{2A}R$(H264A) (blue). $F_0$ represents the average fluorescence intensity before Ado addition, and $\Delta F$ represents the maximum change in fluorescence intensity induced by Ado. The $EC_{50}$ values of Ado for WT $A_{2A}R$, $A_{2A}R$(E169A) and $A_{2A}R$(H264A) were 27 ± 4.0, 36 ± 8.4, and 33 ± 1.8 nM, respectively. Data are shown as the mean ± SEM from at least three independent experiments ($N \geq 3$).

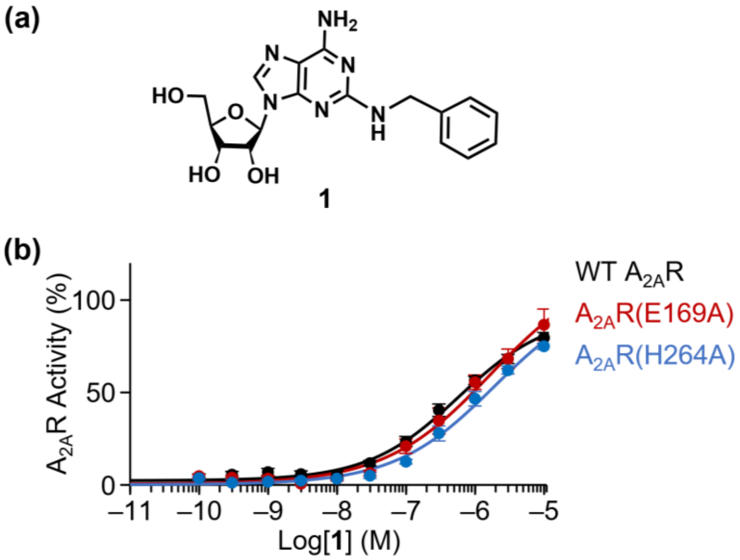


**Figure S5. Evaluation of the agonist activity of 2-substituted adenosine derivative 1 at WT $A_{2A}R$, $A_{2A}R$(E169A) and $A_{2A}R$(H264A).**

(a) Chemical structure of **1**, 2-substituted adenosine derivative. (b) Compound **1**-induced $Ca^{2+}$ responses in HEK293 cells co-expressing $A_{2A}R$ and $G\alpha_{15}$. Concentration-response curves for **1** in cells expressing WT $A_{2A}R$ (black), $A_{2A}R$(E169A) (red) or $A_{2A}R$(H264A) (blue). Percentages of $A_{2A}R$ activity are shown. $A_{2A}R$ activity induced by 1 μM Ado was regarded as 100%. The $EC_{50}$ values of **1** for WT $A_{2A}R$, $A_{2A}R$(E169A) and $A_{2A}R$(H264A) were 580 ± 140, 1,700 ± 840, and 1,900 ± 410 nM, respectively. Data are shown as the mean ± SEM from at least three independent experiments ($N \geq 3$).

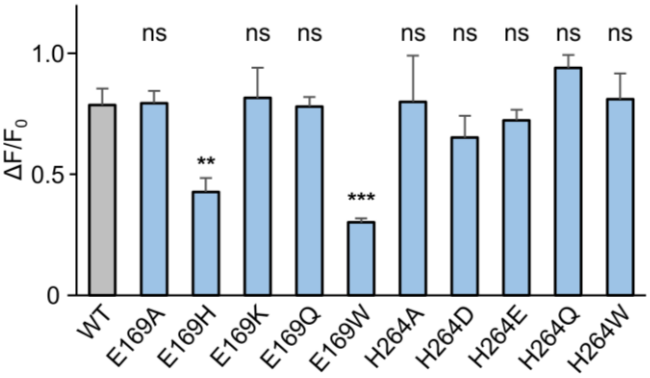


**Figure S6. Evaluation of Ado responsiveness of ECL gate-engineered $A_{2A}R$.**

$Ca^{2+}$ responses induced by 100 nM Ado in HEK293 cells expressing WT $A_{2A}R$ or ECL gate-engineered $A_{2A}R$ are shown. $F_0$ represents the average fluorescence intensity before Ado addition, and $\Delta F$ represents the maximum change in fluorescence intensity induced by Ado. Statistical analysis was performed using one-way ANOVA followed by Dunnett’s multiple comparisons test versus WT $A_{2A}R$. ** $P < 0.01$; *** $P < 0.001$; ns, not significant ($p > 0.05$). Data are presented as mean ± SEM from at least three independent experiments ($N \geq 3$).

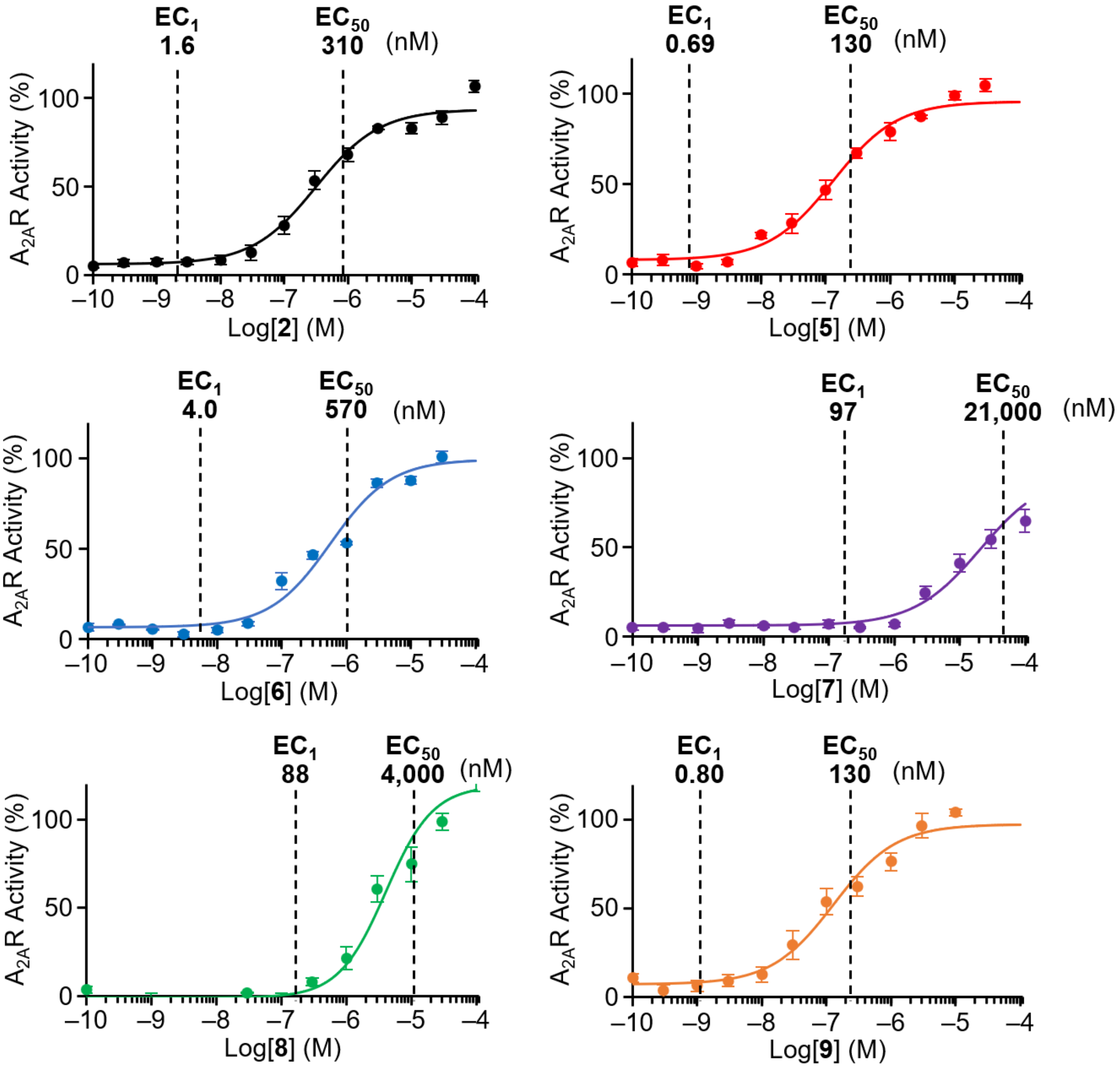


**Figure S7. Agonist activity of 6-substituted adenosine derivatives at WT $A_{2A}R$.**
Agonist-induced $Ca^{2+}$ responses in HEK293 cells co-expressing $A_{2A}R$ and $G\alpha_{15}$. Concentration-response curves for **2**, **5**, **6**, **7**, **8** and **9** in cells expressing WT $A_{2A}R$. Data are shown as the mean ± SEM from at least three independent experiments ($N \geq 3$).

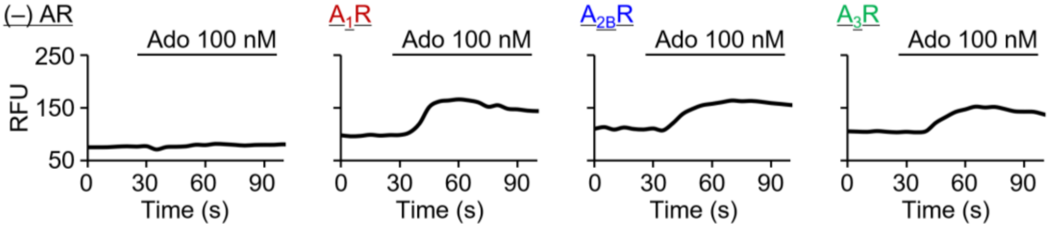


**Figure S8. Evaluation of Ado-induced $Ca^{2+}$ responses in HEK293 cells expressing $G\alpha_{15}$ with or without WT ARs.**
Representative traces of $Ca^{2+}$ responses in cells stimulated with 100 nM Ado (black bar).

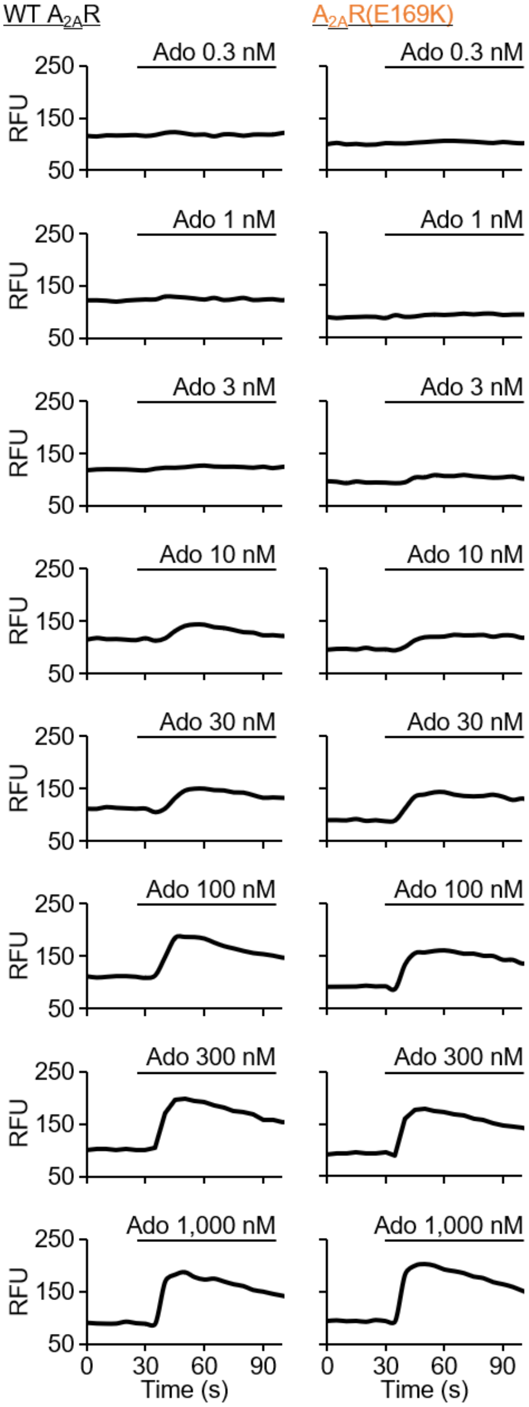


**Figure S9. Ado responsiveness of WT $A_{2A}R$ and $A_{2A}R$(E169K) in HEK293 cells.**
$Ca^{2+}$ responses in HEK293 cells expressing WT $A_{2A}R$ or $A_{2A}R$(E169K) were monitored using Cal-520. Cells were stimulated by increasing concentrations of Ado (black bar). Fluorescence signals are expressed in RFU.

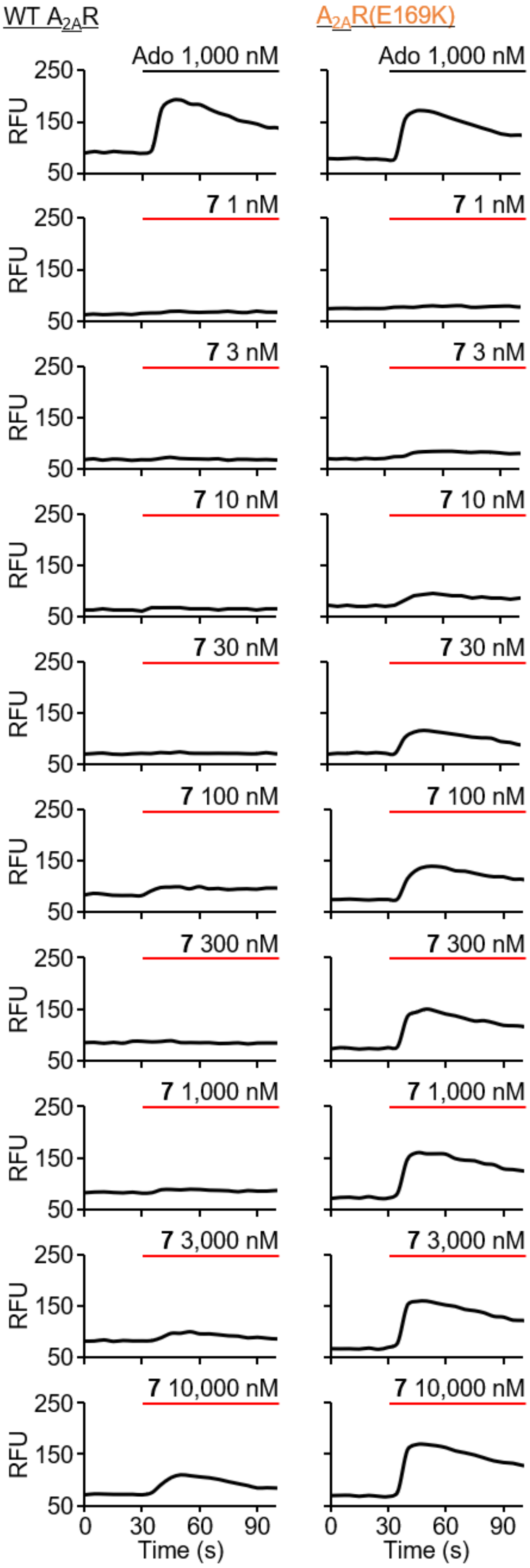


**Figure S10. Agonist responsiveness of WT $A_{2A}R$ and $A_{2A}R$(E169K) in HEK293 cells.**
$Ca^{2+}$ responses in HEK293 cells expressing WT $A_{2A}R$ or $A_{2A}R$(E169K) were monitored using Cal-520. Cells were stimulated with Ado (top, black bar) or increasing concentrations of **7** (red bar). Fluorescence signals are expressed in RFU.

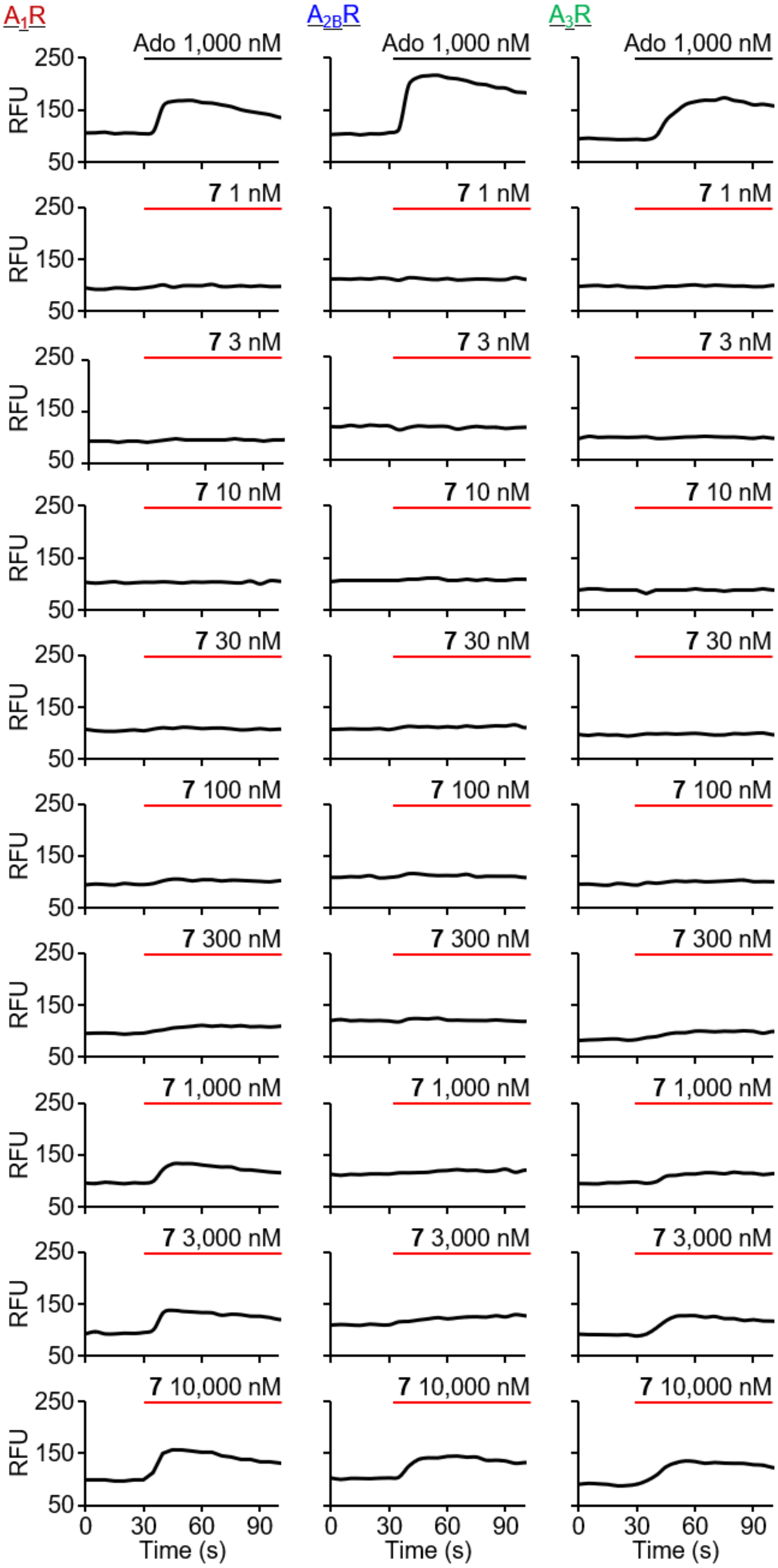


**Figure S11. Agonist responsiveness of $A_1R$, $A_{2B}R$ and $A_3R$ in HEK293 cells.**

$Ca^{2+}$ responses in HEK293 cells expressing $A_1R$, $A_{2B}R$ or $A_3R$ were monitored using Cal-520. Cells were stimulated with Ado (top, black bar) or increasing concentrations of **7** (red bar). Fluorescence signals are expressed in RFU.

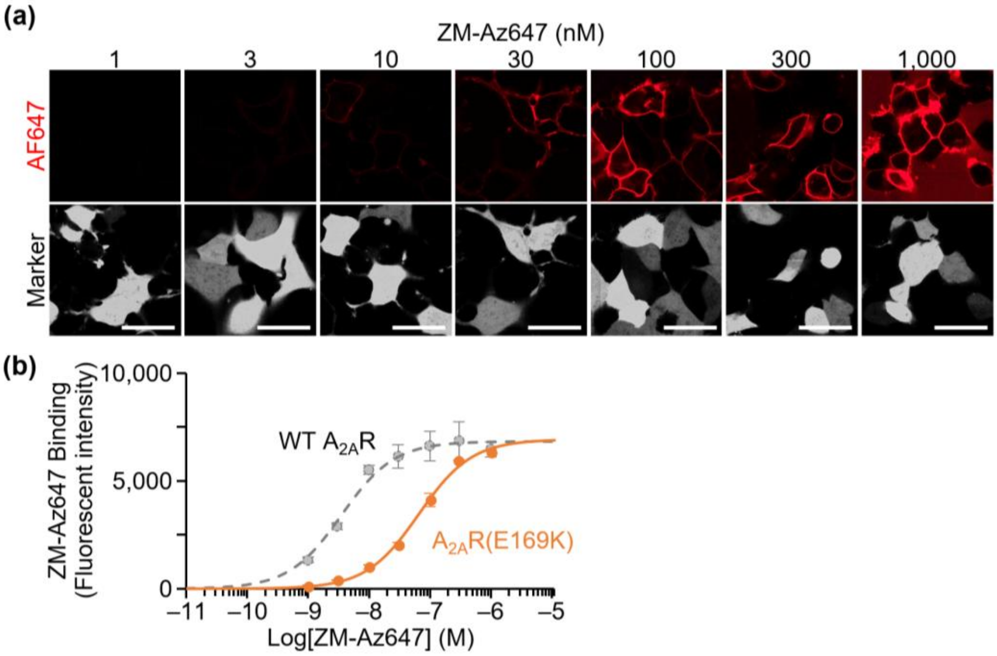


**Figure S12. ZM-Az647 binding to $A_{2A}R(E169K)$ in HEK293 cells.**

(a) Representative images of HEK293 cells expressing $A_{2A}R(E169K)$ incubated with increasing concentrations of ZM-Az647 (upper). AcGFP fluorescence is shown in the lower panels as a transfection marker. Scale bar, 50 µm. (b) Concentration–response curves for ZM-Az647 binding to WT $A_{2A}R$ (gray) and $A_{2A}R(E169K)$ (orange). Cell-surface fluorescence intensity of ZM-Az647 was quantified by confocal microscopy. $K_d$ value of ZM-Az647 was 66 ± 3.3 nM for $A_{2A}R(E169K)$. Data are shown as the mean ± SEM from three independent experiments (>15 cells per condition).

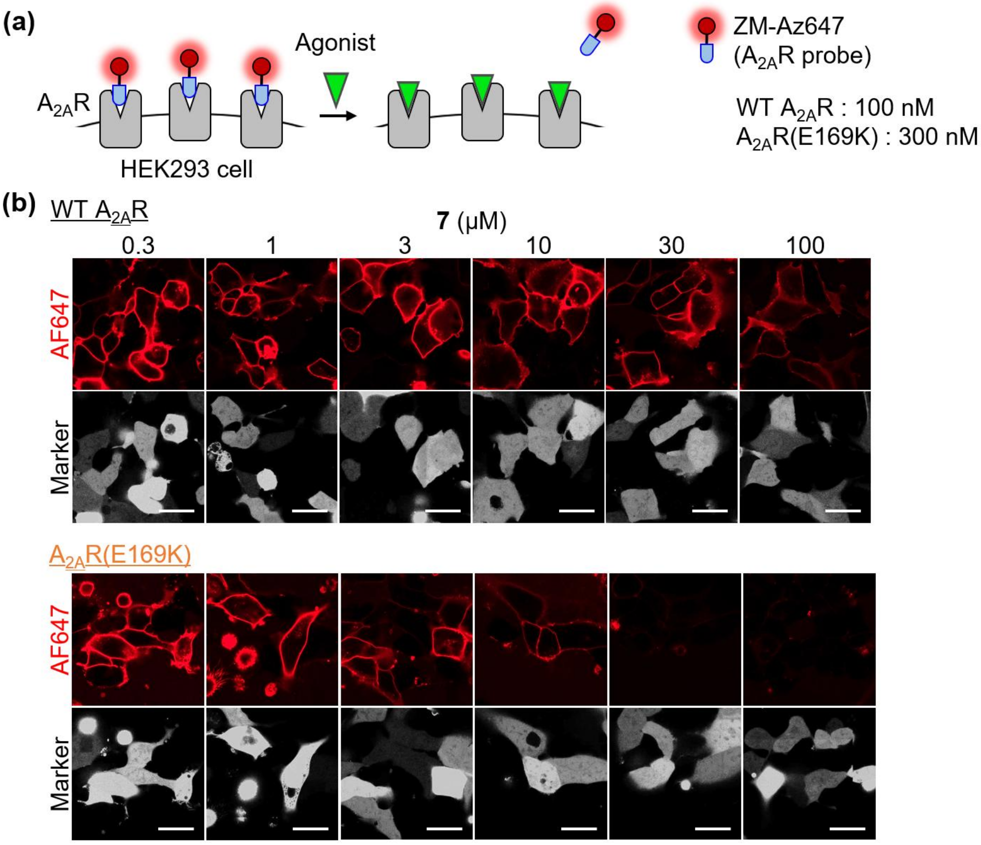


**Figure S13. Competitive binding of ZM-Az647 with 7 to WT $A_{2A}R$ and $A_{2A}R$(E169K).**

(a) Schematic illustration of competitive binding of ZM-Az647 and **7** to $A_{2A}R$. (b) Representative images of HEK293 cells expressing WT $A_{2A}R$ or $A_{2A}R$(E169K) incubated with increasing concentrations of **7** in the presence of ZM-Az647 (100 nM for WT $A_{2A}R$ and 300 nM for $A_{2A}R$(E169K)) (upper). AcGFP fluorescence is shown in the lower panels as a transfection marker. Scale bar, 50 μm.

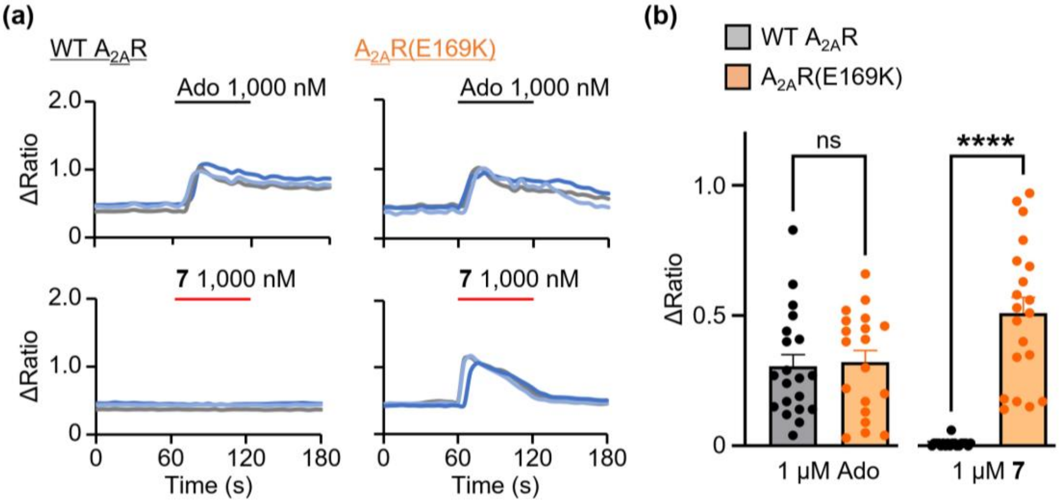


**Figure S14. Agonist responsiveness of $A_{2A}R$ expressed in PC12.**

(a) Representative real-time $Ca^{2+}$ imaging traces from PC12 cells expressing WT $A_{2A}R$ (left) or $A_{2A}R$(E169K) (right). Cells were loaded with 5 μM Fura-2 AM and stimulated with 1,000 nM Ado (black bar, 60–120 s) or 1,000 nM **7** (red bar, 60–120 s). (b) Quantification of single-cell $Ca^{2+}$ responses induced by 1,000 nM Ado or **7** in PC12 cells expressing WT $A_{2A}R$ (black) or $A_{2A}R$(E169K) (orange) ($n > 15$ cells per condition). Data are presented as mean ± SEM (20 cells per condition). ****$P < 0.0001$; ns, not significant (unpaired *t*-test).
